# Increased GSK3β activity inhibits mtDNA replication and impairs mitochondrial function in senescence

**DOI:** 10.64898/2026.11.27.769418

**Authors:** Koen Wentinck, Chengkang Li, Nazek Noureddine, Ana Kitanovic, Federico Uliana, Sandhya Manohar, Benjamin D. Maier, Wenshuo Zhao, Evangelia Petsalaki, Raphael J. Morscher, Gabriel E. Neurohr, Tatjana Kleele

## Abstract

Cellular senescence is an irreversible cell-cycle arrest accompanied by a pro-inflammatory senescence-associated secretory phenotype (SASP) that drives tissue dysfunction and age-related pathologies. Mitochondrial dysfunction and metabolic rewiring are central drivers of senescence, yet the upstream signals that initiate senescence-intrinsic mitochondrial decline remain poorly understood. Here we establish a progressive decline of mitochondrial DNA (mtDNA) levels caused by decreased mtDNA replication, as an early feature of cellular senescence. We identify glycogen synthase kinase 3β (GSK3β) as an upstream regulator of mtDNA replication and metabolic remodeling in senescence. Specifically, increased GSK3β activity depletes mtDNA levels through two parallel mechanisms: transcriptional suppression of mtDNA maintenance factors including TFAM, and metabolic rewiring, resulting in limited aspartate availability for nucleotide synthesis. Accordingly, pharmacological inhibition or genetic knockdown of GSK3β restores aspartate levels, mtDNA replication and mitochondrial membrane potential. Furthermore, GSK3β depletion mitigates the senescence phenotype by decreasing SASP expression and senescence-associated β-galactosidase (SA-β-gal) activity. Together, these findings identify GSK3β as an upstream regulator that couples metabolic rewiring to mtDNA depletion and inflammatory signaling in senescence.

## Introduction

Cellular senescence is a hallmark of aging and defined by a stable cell-cycle arrest in response to damage and stress. Senescent cells contribute to increased inflammation and aging-associated diseases via the senescence-associated secretory phenotype (SASP)^1,2^. Emerging evidence indicates that the establishment and maintenance of senescence are closely linked to changes in mitochondrial function^3^ and cellular metabolism^4^. Consistent with an active regulatory role, mitochondrial depletion suppresses SASP while sustaining a cell cycle arrest^5^.

Mitochondria undergo substantial changes during senescence^3^. Specifically, senescent cells exhibit impaired bioenergetics, such as loss of mitochondrial membrane potential and perturbed redox balance^6–8^. In parallel, senescent cells undergo extensive metabolic reprogramming, characterized by altered TCA cycle flux^4^, as well as enhanced citrate export and fatty acid oxidation (FAO), which together supply acetyl-CoA to enable SASP gene de-repression^9–11^. Beyond bioenergetics and metabolism, senescence is also accompanied by nucleotide imbalance and loss of mtDNA integrity^12,13^ leading to release of mtDNA and RNA into the cytosol, which triggers immune response pathways^14,15^.

Further studies have shown that during aging, mtDNA mutations accumulate^16^, and promoting mtDNA instability via error-prone replication in mice accelerates premature aging and senescence-associated phenotypes^17^. Maintaining mtDNA integrity and copy number is crucial for oxidative phosphorylation (OXPHOS) and downstream TCA cycle flux^18,19^. Conversely, alterations in metabolism can influence mtDNA copy number^21^. For instance, defects in nucleotide synthesis enzymes lead to reduced mtDNA levels^22^. However, most studies on the role of mtDNA in senescence rely on senescence models based on DNA damage induction or telomere attrition^22^. Therefore, it remains unclear whether senescence-associated mitochondrial dysfunction reflects direct damage to mtDNA from senescence induction or is driven by cell-intrinsic senescence pathways. In addition, the upstream signals leading to mitochondrial alterations and the effect of metabolic rewiring on mtDNA integrity remain poorly understood.

Here, using a senescence model driven by prolonged cell cycle arrest without inducing nuclear or mitochondrial DNA damage, we establish GSK3β as a negative regulator of mtDNA replication by restricting aspartate availability for nucleotide biosynthesis and suppressing mtDNA maintenance proteins. We show that knockdown of GSK3β in senescent cells restores mtDNA replication and rescues mitochondrial function. Furthermore, GSK3β depletion mitigates the senescence phenotypes including SASP expression.

## Results

### Palbociclib-induced senescence displays known hallmarks and mitochondrial dysfunction

Most models of cellular senescence are based on accumulation of DNA damage either by direct induction with irradiation and drug treatment or by extended rounds of cell division and telomere shortening^23^. To identify pathways that induce mitochondrial dysfunction independent of nuclear DNA damage, we took advantage of a model where senescence is induced by prolonged G_1_ cell-cycle arrest through the CDK4/6 inhibitor palbociclib (**Fig. 1 a**), which does not induce accumulation of DNA damage^24,25^. Retinal pigment epithelial (RPE1) cells treated with palbociclib for seven days displayed increased expression of SASP genes compared to cycling (non-treated) cells (**Fig. 1 b**) and were positive for senescence-associated β-galactosidase (SA-β-gal) staining (**Fig. 1 c, Extended Data Fig. 1 a**). After two days of palbociclib treatment, cells did not show markers of senescence yet, hereafter referred to as “early-arrested” cells (**Fig. 1 a, c, Extended Data Fig. 1 a**).

**Figure 1:**
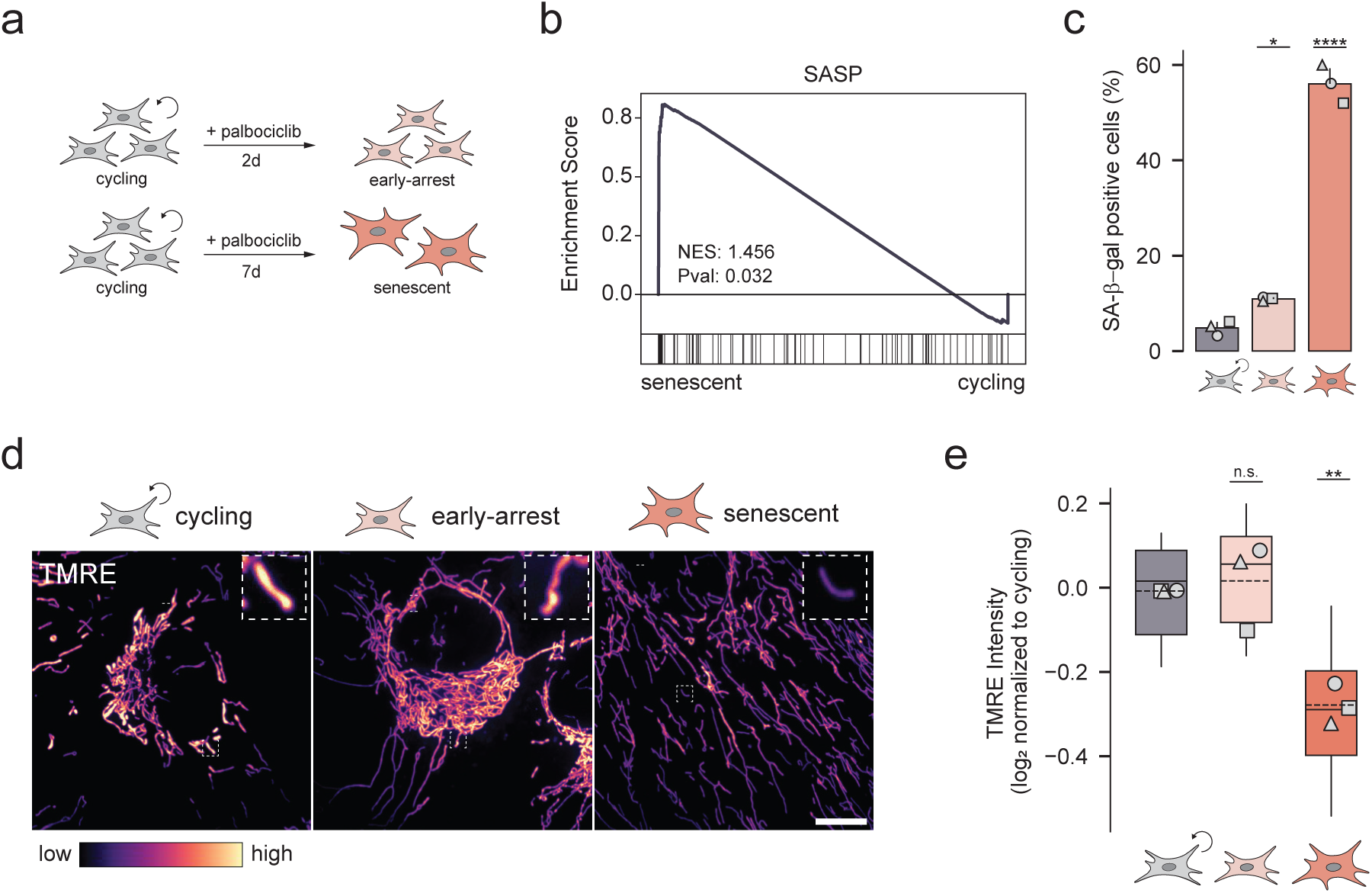
Palbociclib-induced senescence displays senescence hallmarks and mitochondrial dysfunction. **a**, Schematic of palbociclib-induced senescence **b**, Gene set enrichment analysis (GSEA) using the SenMayo gene set on transcriptomes of senescent (7d palbociclib) versus cycling (non-treated) RPE1 cells. **c**, Percentage of SA-β-gal positive cells across cycling (non-treated), early-arrest (2d palbociclib) and senescent (7d palbociclib) RPE1 cells. Data are shown as mean ± s.d. from n=3 biological replicates with identical symbol shapes denoting the same independent experiment. **d**, Mitochondrial membrane potential per cell from iSIM movies of tetramethylrhodamine ethyl ester (TMRE)-stained mitochondria in cycling (non-treated), early-arrest (2d palbociclib) and senescent (6d palbociclib) RPE1 cells. Scale bar, 10 μm. **e**, Average TMRE intensity per cell log_2_ normalized to cycling cells. Grey symbols show the mean of each biological replicate (n=3), with identical symbol shapes denoting the same independent experiment; line, median; dashed line, mean, bounds of box 25th–75th percentiles; whisker, 10th–90th percentiles. Statistical significance was derived using one-way ANOVA on replicate means followed by Dunnett’s multiple comparisons test against cycling (**c, e**). * p<0.05,** p<0.01, ****p<0.0001, n.s. p>0.05.

To determine whether our non-genotoxic model recapitulates established mitochondrial hallmarks of senescence, we first assessed mitochondrial physiology and morphology, which are often altered in senescent cells^3^. Critical for mitochondrial function is the maintenance of mitochondrial membrane potential (Δ**Ψ***_m_*), which is generated by the ETC and required for ATP production via OXPHOS. Live-cell super-resolution microscopy of RPE1 cells stained with the potentiometric dye tetramethylrhodamine ethyl ester (TMRE) revealed a significant reduction in Δ**Ψ***_m_* in senescent cells compared to cycling and early arrested cells (**Fig. 1 d, e**). Previous studies have also reported increased reactive oxygen species (ROS)^5^, decreased mitophagy^26^, and hyper-elongated mitochondria^3^ in senescent cells. We therefore measured mitochondrial ROS using MitoSOX red staining and did not find a significant increase in mitochondrial superoxide levels in senescent cells (**Extended Data Fig. 1 b, c**). Furthermore, live-cell imaging of mitochondrial pH-sensitive reporter mtKEIMA^27^ showed an increased fraction of acidic mitochondria in senescent cells, indicative of either enhanced mitophagy or impaired degradation of mitochondria by the lysosome (**Extended Data Fig. 1 d, e**). Similarly, super-resolution structured illumination microscopy (SIM) of PKmito Orange-stained cells showed no significant alterations in mitochondrial length (**Extended Data Fig. 1 f, g**). Together, these findings show that —unlike DNA-damage induced senescence—prolonged cell-cycle arrest leaves mitochondrial morphology and redox balance undisturbed while selectively inducing mitophagic flux and Δ**Ψ***_m_* depolarization pointing specifically to impaired ETC and OXPHOS function.

### Reduced mtDNA replication is associated with decreased mtDNA levels in senescent cells

To reveal the underlying molecular mechanisms which lead to loss of mitochondrial membrane potential in senescence, we performed label-free quantitative proteomics on mitochondrial-enriched fractions from senescent and cycling cells. Gene set enrichment analysis (GSEA) revealed a strong decrease in mitochondrial proteins involved in mtDNA replication, transcription and translation (termed “Mitochondrial Central Dogma”) in senescent cells (**Fig. 2 a**). Key proteins of mtDNA replication, including TFAM^28^, POLRMT^29^, TFB2M^30^ and MGME1^31^ were downregulated in senescent cells compared to cycling cells (**Fig. 2 b**). To determine whether this suppression of the mtDNA maintenance machinery represents a conserved feature of senescence beyond palbociclib-treated RPE cells, we analyzed proteomic signatures from the SenCat dataset^32^, which contains protein levels in different cell types after treatment with various senescence inducers. Notably, TFAM, POLRMT, TFB2M, and MGME1 were consistently downregulated across most senescence conditions (**Extended Data Fig. 2a**), suggesting that these changes are a generalizable feature across distinct cell types and senescence triggers.

**Figure 2:**
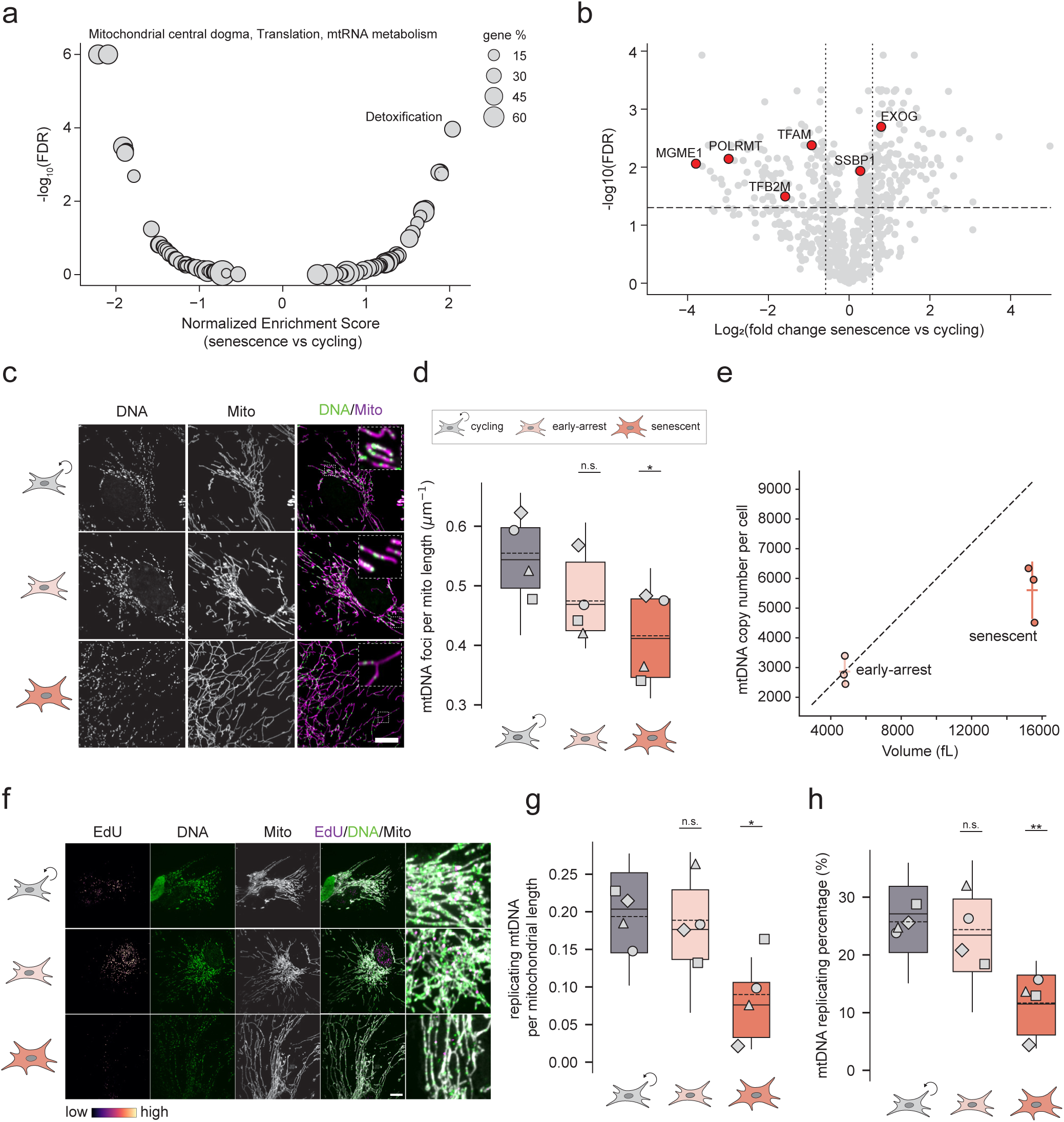
mtDNA maintenance factors and mtDNA levels are decreased in senescent cells. **a**, Gene set enrichment analysis (GSEA) of MitoCarta 3.0 pathways in mitochondrial-enriched proteomics of senescent (6d palbociclib) compared to cycling (non-treated) cells. The top 4 enriched pathways are annotated. **b**, Volcano plot of mitochondrial-enriched proteomics in senescent (6d palbociclib) and cycling cells highlighting proteins involved in mtDNA replication and maintenance (red circles). **c**, Representative live-cell iSIM images of mitochondria (PKMito Orange “PKMO”) and mtDNA (SYBR Gold) in cycling (non-treated), early-arrest (2d palbociclib) and senescent (6d palbociclib) RPE1 cells. Scale bar, 10 μm. **d**, Average number of mtDNA foci per mitochondrial length. **e**, mtDNA copy number per cell plotted against cell volume in early-arrest (2d palbociclib) and senescent (6d palbociclib) cells. Data shown as mean ± s.d. from n=3 biological replicates. Dashed line shows proportional increase with cell size relative to early-arrested cells. **f**, Representative iSIM images of cycling, early arrested and senescent cells where replicating mtDNA (EdU), mtDNA (anti-DNA) and mitochondria (Mitotracker DeepRed) were labeled. Scale bar, 10 μm. **g**, Average number of replicating mtDNA per mitochondrial length. **h**, Average percentage of replicating mtDNA. In **d**, **g** and **h**, grey symbols show the mean of each biological replicate (n=4), with identical symbol shapes across conditions denoting the same independent experiment; line, median; dashed line, mean, bounds of box 25th–75th percentiles; whisker, 10th–90th percentiles. Statistical significance was derived using one-way ANOVA on replicate means followed by Dunnett’s multiple comparisons test against cycling cells (**d**, **g**, **h**). *p < 0.05, ** p<0.01, ***p<0.001, n.s. p>0.05.

Since decreased levels of mtDNA maintenance proteins have been shown to modulate mtDNA copy number and stability^33^, we investigated if mtDNA levels are altered in senescent cells. Using live-cell super-resolution microscopy, we quantified mtDNA foci per mitochondrial length and indeed observed an approximately 25 percent decrease in senescent cells compared to early-arrested and cycling cells (**Fig. 2 c, d**). We confirmed this finding with immunofluorescence staining against DNA and mitochondrial outer membrane protein TOMM20 and observed a similar decrease in mtDNA foci in senescent cells (**Extended Data Fig. 2 b, c**). To test whether the reduction in mtDNA foci corresponded to a decrease in mtDNA levels we performed whole genome sequencing. Plotting mtDNA copy number against cell volume, we observed that during palbociclib treatment mtDNA copy number does not increase at the same rate as cell volume when extrapolated from early-arrested cells (**Fig. 2 e**). Notably, our sequencing data did not reveal significant changes in heteroplasmy or mtDNA mutations indicating mtDNA integrity was not impacted (**Extended Data Fig. 2 d, e, f**). These results show that downregulation of mtDNA replication proteins is associated with decreased mtDNA levels in senescent cells.

The observed decrease of mtDNA levels during senescence progression could be explained either by a decrease in mtDNA replication while cells still accumulate biomass, or by release of mtDNA into the cytosol, which has been reported for several models of cellular senescence^13,14,34^. To test if senescent cells release mtDNA into the cytosol, we performed immunofluorescence labeling of mtDNA and TOMM20 and quantified cytosolic mtDNA foci (**Extended Data Fig. 2 b, g, h**). Although cytosolic mtDNA foci seem to be slightly elevated in senescent cells, this increase was not significant, especially when normalized to cell size, suggesting that this is not the main mechanism of mtDNA loss in senescent cells. Therefore, we next investigated if the decrease in mtDNA foci in senescent cells is caused by a decline in mtDNA replication. For this we visualized replicating mtDNA by 5-ethynyl-2’-deoxyuridine (EdU) labeling and found that EdU incorporation in mtDNA is significantly lower in senescent cells compared to cycling and early-arrested cells (**Fig. 2 f, g, h**). Together, these data suggest that the decrease in mtDNA levels in senescence is caused by reduced mtDNA replication rather than release of mtDNA into the cytosol.

### Increased GSK3β activity reduces mtDNA replication in senescence

To determine which signaling pathway could be involved in the reduced mtDNA replication in senescent cells, we performed quantitative phospho-proteomics. To identify upstream kinases, we applied PhosX^35^, an unbiased algorithm that predicts kinase activity based on differential phosphorylation of known substrates. To specifically capture signaling changes emerging during senescence progression and filter out direct effects of acute CDK4/6 inhibition by palbociclib we ranked kinases based on altered activity in senescent cells compared to early arrested cells and shortlisted the top five positively and negatively enriched kinases (**Fig. 3 a**). From these candidates, we decided to focus on glycogen synthase kinase 3β (GSK3β), since GSK3β has been associated with mtDNA copy number and mitochondrial metabolism in neurons and skeletal muscle cells^36,37^. Canonically, GSK3β is known for regulating glucose metabolism by inhibition of glycogen synthase and β-catenin degradation in Wnt signaling, both processes associated with senescence^38–40^. In support of increased GSK3β activity in senescent cells, we detected decreased inhibitory phosphorylation at serine 9 on GSK3β (**Fig. 3 b**) and a ∼ 40% increase in GSK3β protein levels in senescent cells (**Fig. 3 c, d**).

**Figure 3:**
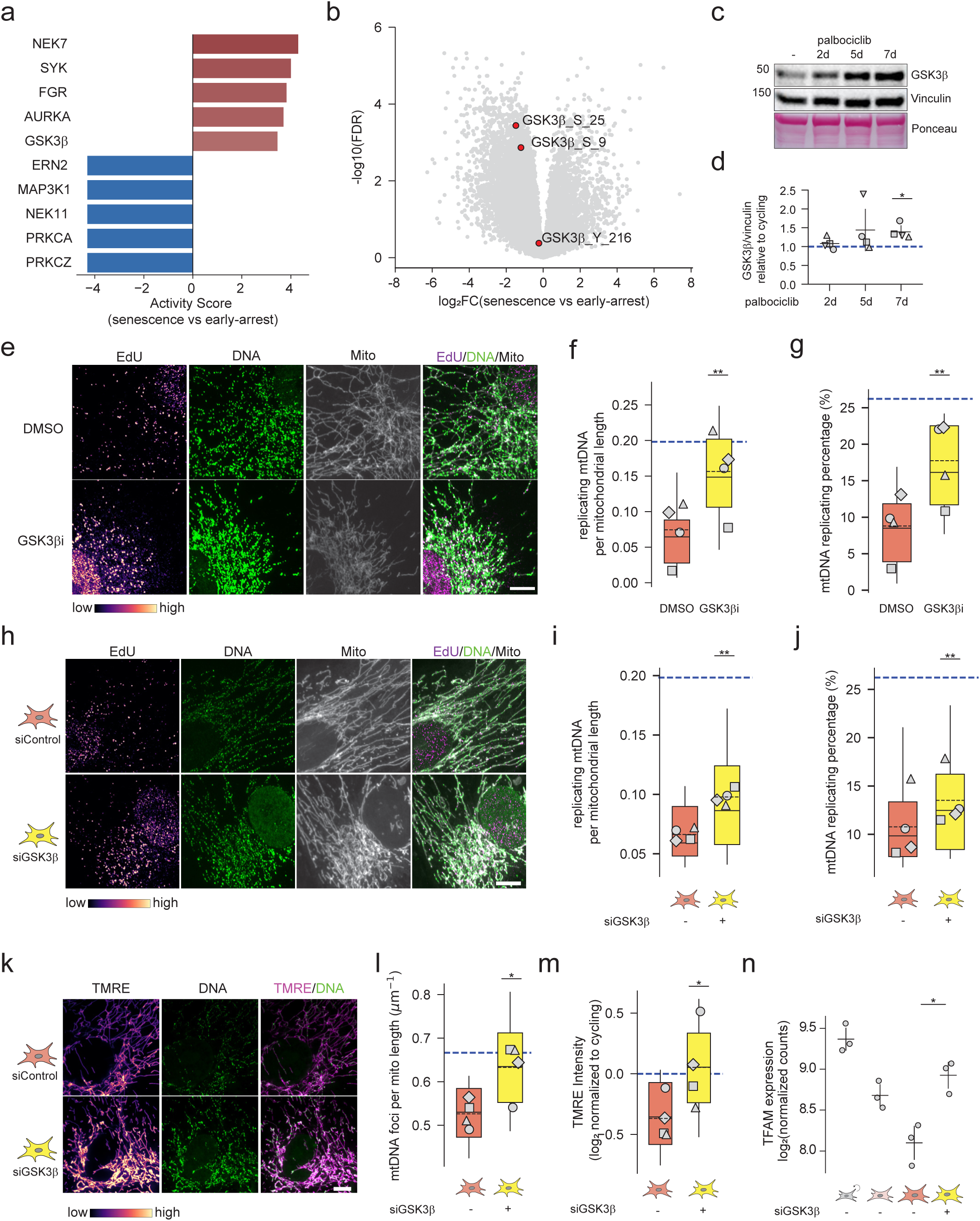
Increased GSK3β activity in senescent cells restricts mtDNA replication. **a, b**, PhosX activity scores of differentially phosphorylated peptides from whole cell proteomics of senescent (7d palbociclib) and early-arrest (2d palbociclib) cells, showing the top 5 kinases with the lowest and highest activity scores. **b**, Volcano plot of phosphorylated peptides in senescent (7d palbociclib) versus early arrested (2d palbociclib) cells, with GSK3β-derived peptides highlighted in red. **c**, Western blot analysis of GSK3β protein levels from cells treated with palbociclib for 0–7 days at different timepoints of senescence induction (loading controls: vinculin and ponceau staining) **d**, Fold change in GSK3β protein expression relative to cycling (non-treated) cells, normalized to vinculin. Dotted blue line indicates average value of cycling cells **e**, Representative iSIM images of senescent (7d palbociclib) cells treated for 1 day with vehicle control (DMSO) or GSK3β inhibitor Laduviglusib (“GSK3βi”) and labeled for replicating mtDNA (EdU), mtDNA (anti-DNA) and mitochondria (Mitotracker DeepRed). Scale bar, 10 μm. **f**, **g**, Replicating mtDNA per mitochondrial length (**f**) and percentage of replicating mtDNA (**g**) in DMSO and GSK3βi treated senescent (7d palbociclib) cells. Dotted blue line indicates average value of cycling cells. **h**, Representative iSIM images of senescent (7d palbociclib) cells treated with non-targeting control siRNA (siControl) or GSK3β siRNA (siGSK3β) and labeled for replicating mtDNA (EdU), mtDNA (anti-DNA) and mitochondria (Mitotracker DeepRed). Scale bar, 10 μm. **i**, **j**, Replicating mtDNA per mitochondrial length (**i**) and percentage of replicating (EdU positive) mtDNA (**j**) in senescent (7d palbociclib) cells treated with siControl or siGSK3β. Dotted blue line indicates average value of cycling cells. **k**, Representative live-cell iSIM images of senescent (7d palbociclib) cells treated with non-targeting control (siControl) or GSK3β siRNA (siGSK3β), where mitochondrial membrane potential (TMRE) and mtDNA (SYBR Gold) were labeled. Scale bar, 10 μm. **l**, **m**, mtDNA foci per mitochondrial length (**l**) and average TMRE intensity per cell log_2_ normalized to cycling (non-treated) cells (**m**) in senescent (7d palbociclib) cells treated with siControl or siGSK3β. Dotted blue line indicates average value of cycling cells. **n**, Normalized *TFAM* expression values from RNAseq in cycling (non-treated), early arrested (2d palbociclib) and senescent (7d palbociclib) cells treated with siControl or siGSK3β. Data are shown as mean ± s.d from three biological replicates (n=3). In **f**, **g**, **i**, **j**, **l** and **m** grey symbols show the mean of each biological replicate (n=4), with identical symbol shapes across conditions denoting the same independent experiment; line, median; dashed line, mean, bounds of box 25th–75th percentiles; whisker, 10th–90th percentiles. Statistical significance was derived from using a two-sided one-sample *t*-test comparing 7d palbociclib against one (**d**), paired two-sided Student’s *t*-tests on replicate means (**f, g, i, j, l, m**), two-sided Student’s *t*-test comparing siGSK3β to siControl (**n**). *p < 0.05, **p<0.01, n.s. p>0.05.

To determine whether increased GSK3β activity is responsible for decreased mtDNA replication in senescence, we treated senescent cells with Laduviglusib, an inhibitor of GSK3β. We quantified mtDNA replication upon GSK3β inhibition and found that mtDNA replication was restored in senescent cells (**Fig. 3 e, f, g**). To exclude that the increase in mtDNA replication in senescence is caused by off-target effects of Laduviglusib, we used siRNA mediated knockdown of GSK3β, which also resulted in increased mtDNA replication in senescent cells (**Fig. 3h, i, j; Extended Data Fig. 3 a**). Nevertheless, knockdown of GSK3β did not rescue mtDNA replication to the same extent as the inhibitor, potentially due to compensatory effects or incomplete knock-down. Additionally, we found that GSK3β inhibition increases mtDNA replication and and mtDNA levels in cycling cells (**Extended Data Figure 3 b, c, d**) as well as iPSC-derived neurons (**Extended Data Fig. 3 e, f, g**). These results indicate that the effect of GSK3β on mtDNA replication and levels is not restricted to senescence but extends to proliferating and postmitotic cell-types.

Since GSK3β impacts mtDNA replication, we went on to test if depleting GSK3β before senescence induction would restore mtDNA levels and rescue mitochondrial dysfunction. Indeed, we found that GSK3β knockdown restored mtDNA levels to values observed in cycling cells (**Fig. 3 k, l**). Strikingly, we also observed that mitochondrial membrane potential was restored in GSK3β siRNA senescent cells (**Fig. 3 k, m**). Importantly, GSK3β depletion did not result in senescent cells of smaller size, so effects of GSK3β knockdown were not due to alterations in cell size (**Extended Data Fig. 3 h**). Together, these findings indicate that GSK3β activity restricts mtDNA replication and abundance in senescence and support a model in which GSK3β-driven mtDNA depletion underlies the loss of mitochondrial membrane potential.

To elucidate the mechanism through which GSK3β impacts mtDNA replication, we performed RNA sequencing of control and siGSK3β-treated senescent cells. GSEA revealed a significant increase in the expression of genes involved in mtDNA transcription, translation and replication upon siGSK3β treatment (**Extended Data Fig. 3 i**). Specifically examining *TFAM*, a central factor in mtDNA replication, we found that its transcript levels were significantly increased and restored to levels of early-arrested cell upon GSK3β knockdown (**Fig. 3 n, Extended Data Fig. 3 j**). Since *TFAM* levels tightly control mtDNA replication and copy number^28^, we speculate that GSK3β controls mtDNA replication through regulation of *TFAM* expression. *TFAM* transcription was shown to be promoted by the peroxisome proliferator-activated receptor gamma coactivator 1-alpha (PGC1α) and previous studies have suggested a role for GSK3β in regulating PGC1α activity^36^. Therefore, we probed PGC1α activity in response to GSK3β knockdown in senescent cells by analyzing the expression of PGC1α target genes. We found that only 3 out of 17 PGC1α target genes were significantly increased upon GSK3β knockdown (**Extended Data Fig. 3 k**). Collectively these data suggest that GSK3β hyperactivity suppresses mtDNA replication in senescence at least in part by limiting *TFAM* expression independently of PGC1α.

### GSK3β depletion in senescent cells rescues mtDNA replication via aspartate abundance

Since mitochondrial function, as well as mtDNA homeostasis, are closely intertwined with cellular metabolism, we next investigated whether metabolic remodeling occurs in palbociclib-induced senescence. We therefore performed untargeted metabolomics on cycling, early-arrested, and senescent cells. Metabolomic profiling revealed a progressive reduction in TCA cycle intermediates across senescence induction, accompanied by a significant decrease in aspartate abundance in senescent compared to cycling cells (**Fig. 4 a, b**). Aspartate is essential for *de novo* purine and pyrimidine biosynthesis and its levels are tightly connected to OXPHOS^41,42^. Therefore, decreased aspartate levels could indicate impaired mitochondrial function and could affect nucleotide synthesis.

**Figure 4:**
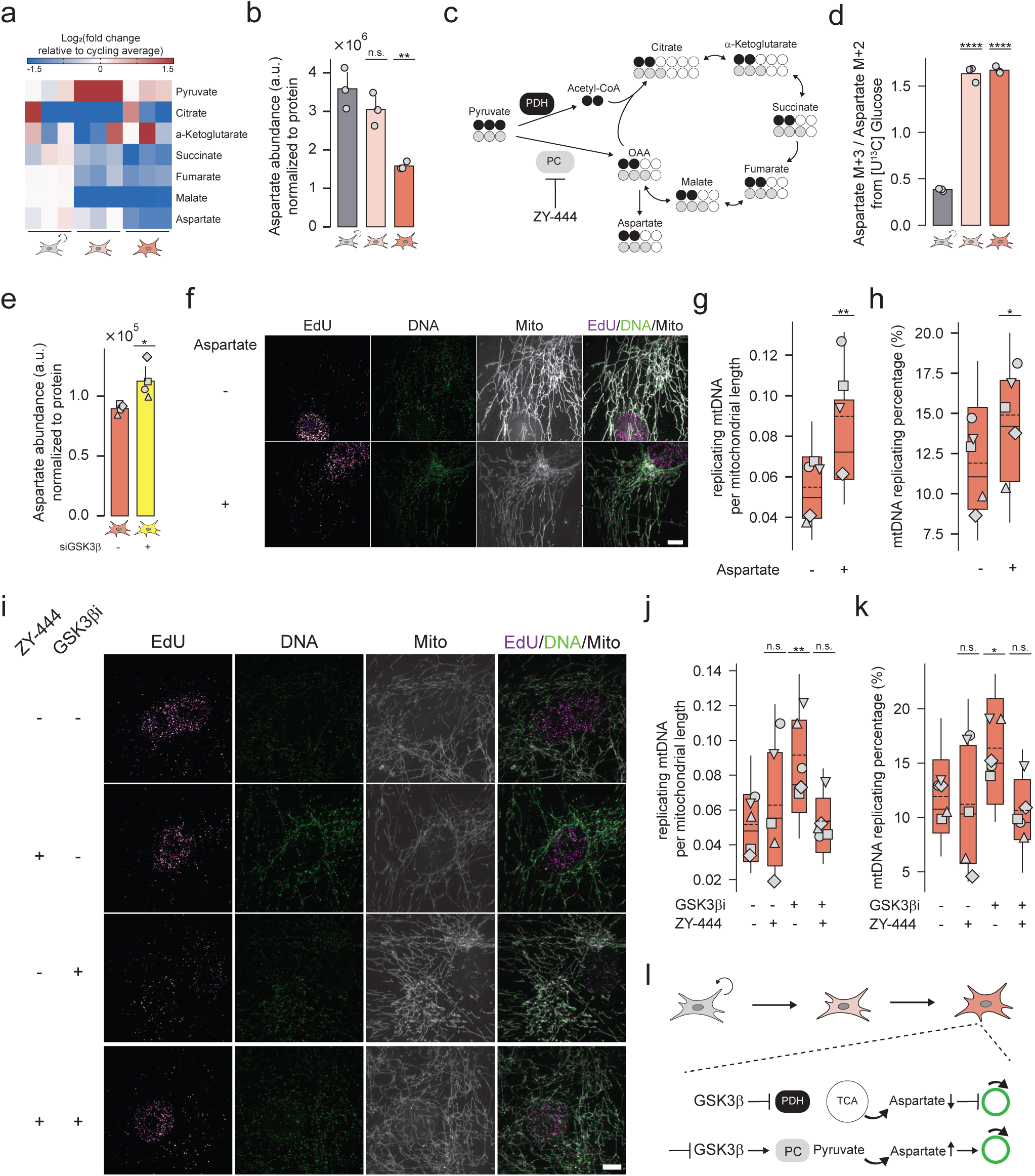
Restoration of mtDNA replication upon GSK3β depletion is dependent on PC-mediated aspartate availability in senescent cells. **a**, Log_2_(fold change) of indicated total metabolite abundances across cycling (non-treated), early-arrested (3d palbociclib) and senescent (7d palbociclib) cells. **b**, Aspartate abundances from untargeted metabolomics across cycling (non-treated), early-arrested (3d palbociclib) and senescent (7d palbociclib) cells. **c**, Schematic illustrating [U-¹³C] glucose-derived carbon entry into the TCA cycle and aspartate through pyruvate carboxylase (PC; m+3) and pyruvate dehydrogenase (PDH; m+2). ZY-444 is a pharmacological inhibitor of PC. **d**, Aspartate m+3 over aspartate m+2 labeling ratio in cycling (non-treated), early arrest (1d palbociclib) and senescent (7d palbociclib) cells grown in media containing [U-^13^C] glucose. **e**, Aspartate abundances from untargeted metabolomics comparing senescent (7d palbociclib) cells treated with non-targeting control siRNA (siControl) or GSK3β siRNA (siGSK3β). **f**, Representative iSIM images of senescent cells (7d palbociclib) with and without 1 day aspartate supplementation (10 mM), where replicating mtDNA (EdU), mtDNA (anti-DNA) and mitochondria (Mitotracker DeepRed) were labeled. Scale bar, 10 μm. **g**, **h**, Average number of replicating mtDNA per mitochondrial length per cell (**g**) and percentage of replicating mtDNA per cell (**h**) in senescent (7d palbociclib) cells with and without 1 day aspartate supplementation. **i**, Representative iSIM images of senescent (7d palbociclib) cells treated for 1 day with DMSO or GSK3β inhibitor Laduviglusib (GSK3βi) and/or PC inhibitor ZY-444, where replicating mtDNA (EdU), mtDNA (anti-DNA) and mitochondria (Mitotracker DeepRed) were labeled. Scale bar, 10 μm. **j**, Average number of replicating mtDNA per mitochondrial length per cell (**j**) and percentage of replicating mtDNA per cell (**k**) in senescent (7d palbociclib) cells treated for 1 day with DMSO or GSK3β inhibitor Laduviglusib (GSK3βi) and/or PC inhibitor ZY-444. **l,** Schematic illustrating the metabolic mechanism through which GSK3β inhibition increases mtDNA replication in senescent cells. In **b**, **d**, and **e** bar graphs represent means ± s.d and grey symbols represents three (**b**, **d;** n=3) or four (**e**; n=4) independent biological replicates. In **g**, **h**, **j** and **k**, grey symbols show the mean of each biological replicate (n=5), with identical symbol shapes across conditions denoting the same independent experiment; line, median; dashed line, mean, bounds of box 25th–75th percentiles; whisker, 10th–90th percentiles. Statistical significance was determined using one-way ANOVA followed by Dunnett’s multiple comparisons test against cycling cells (**b, d**), using paired two-sided Student’s *t*-test (**e**), using paired two-sided Student’s *t*-test on biological replicate means (**g**, **h**), using independent paired two-sided Student’s *t*-test on biological replicate means comparing each condition to the condition without GSK3βi and ZY-444 treatment (**j**, **k**). *p < 0.05, ** p<0.01, ***p<0.001, ****p<0.0001, n.s. p>0.05.

To further investigate why aspartate abundance changes in senescence, we performed stable isotope-tracing using U-^13^C glucose. Two major pathways incorporate glucose-derived carbons into the backbone of oxaloacetate (OAA) that gives rise to aspartate by transamination (**Fig. 4 c**). These pathways lead to distinct isotope labeling patterns of aspartate and are catalyzed via pyruvate dehydrogenase (PDH; yielding m+2 labeling) or pyruvate carboxylase (PC; yielding m+3 labeling), respectively. Induction of senescence led to an elevated m+3/m+2 aspartate ratio, indicating a shift to an increased relative flux through PC over PDH, as compared to cycling cells (**Fig. 4 d**). At the same time TCA intermediates citrate, α-ketoglutarate and succinate displayed only modest m+3 incorporation alongside reduced m+2 labeling indicating that OAA synthesized by PC is a minor contribution to forward TCA cycle (**Extended Data Fig. 4 a**). In parallel, m+2 labeling of TCA intermediates decreased in senescence suggesting lower activity of PDH (**Extended Data Fig. 4 b,c**). Together, these data suggest that the decrease in aspartate abundance in senescent cells is functionally accompanied by a relative shift in glucose routing towards PC over OXPHOS-dependent TCA cycle metabolism.

Since GSK3β regulates glucose metabolism and improved mitochondrial function, we next examined whether GSK3β alters metabolite abundances. We found that GSK3β knockdown partially restored aspartate levels in senescent cells (**Fig. 4 e**), even though most TCA cycle intermediates remained reduced, suggesting that forward TCA might not be increased (**Extended Data Fig. 4 d**). This indicates that GSK3β knockdown reverses a subset of the senescence-associated metabolic alterations.

Since cells require aspartate for nucleotide synthesis, we next investigated if the observed metabolic alterations contribute to a decline in mtDNA replication in senescent cells. We therefore supplemented senescent cells for 1 day with 10 mM aspartate^43^. Supplementation of aspartate restored mtDNA replication by roughly 20%, indicating that aspartate levels are one of the limiting factors for mtDNA replication in senescence (**Fig. 4 f-h**). To test whether the restoration of mtDNA replication upon GSK3β inhibition depends on PC-mediated aspartate synthesis, we treated cells with the pharmacological PC inhibitor ZY-444. Inhibition of PC prevented mtDNA replication increase but did not alter mtDNA replication in senescent cells without GSK3β inhibition (**Fig. 4 i-k**). These data suggest changes in metabolism could contribute to decreased mtDNA replication in senescent cells by restricting aspartate availability for nucleotide production. This indicates that GSK3β-mediated metabolic alterations in senescence act upstream of mtDNA replication, rather than arising as a downstream consequence of mtDNA loss.

### GSK3β knockdown reduces FAO in senescence

Previous studies have reported that elevated fatty acid oxidation (FAO) is associated with cellular senescence and can drive senescence-associated phenotypes, such as SASP expression and cell cycle arrest, during the DNA damage-induced senecence^9,10^. To measure FAO during senescence progression, we traced U-^13^C palmitate in cells undergoing senescence induction. Senescent cells showed increased m+2 labeling of TCA cycle intermediates from U-^13^C palmitate, indicating increased FAO (**Fig. 5 a, Extended Data Fig. 5a-d**). Consistently, the abundance of mitochondrial proteins involved in FAO was increased in senescent cells (**Fig. 5 b**). Together, these findings indicate that senescent cells upregulate FAO even in the absence of the DNA damage response, although palmitate-derived carbons contribute a smaller fraction to the TCA cycle than glucose.

**Figure 5:**
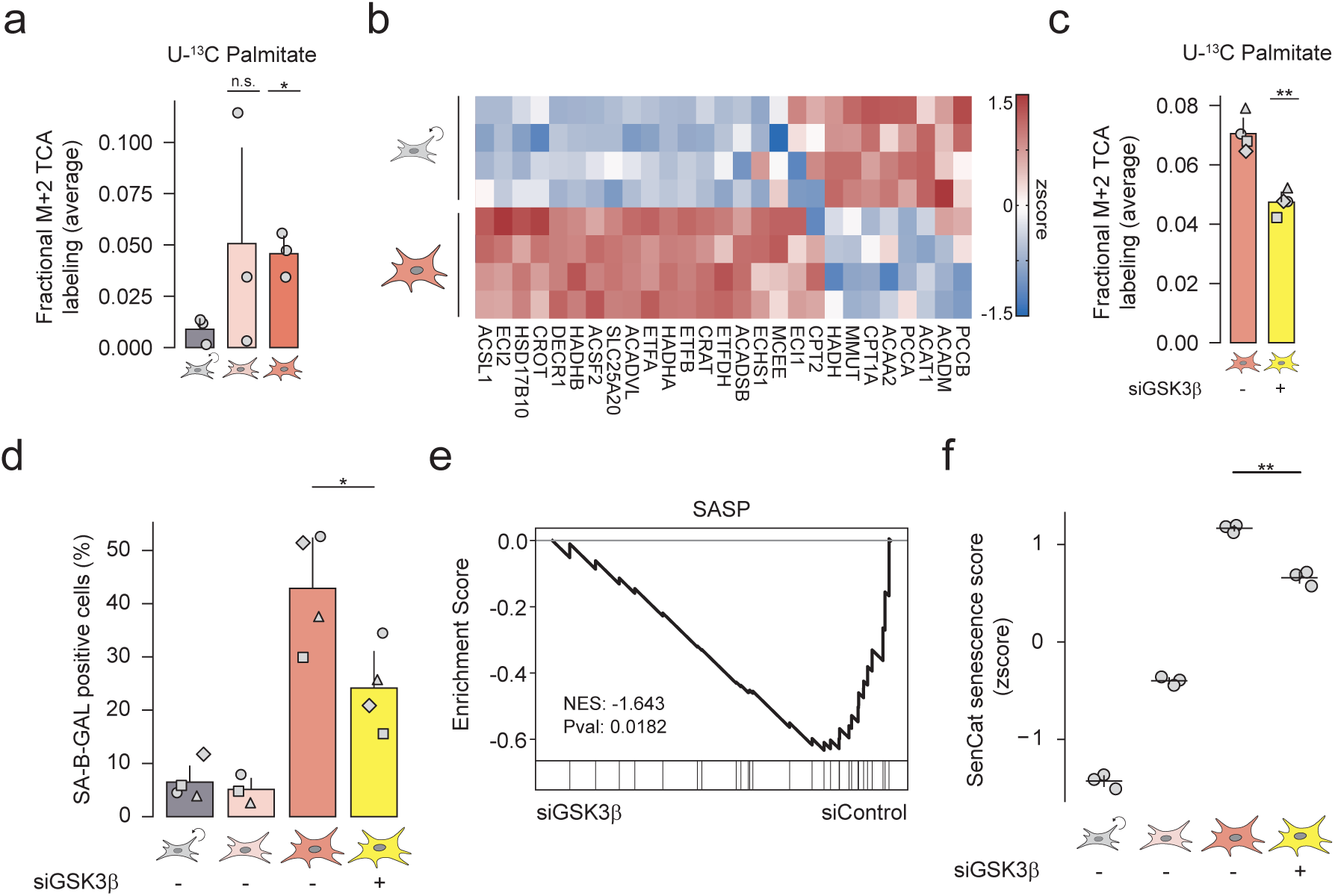
GSK3β depletion attenuates FAO and mitigates the senescence phenotype. **a**, Average fractional labelling of m+2 from [U-^13^C] palmitate to the TCA cycle intermediates citrate, α-ketoglutarate, succinate, fumarate, malate, aspartate comparing cycling (non-treated), early-arrest (1d palbociclib) and senescent (7d palbociclib) cells. **b**, Protein levels of mitochondrial proteins involved in fatty acid oxidation from mitochondrial-enriched proteomics in senescent (7d palbociclib) relative to cycling (non-treated) cells. **c**, Average fractional labelling of m+2 labeling from [U-^13^C] palmitate to the TCA cycle intermediates citrate, α-ketoglutarate, succinate, fumarate, malate, aspartate in senescent (7d palbociclib) cells treated with non-targeting control siRNA (siControl) or GSK3β siRNA (siGSK3β). **d**, Percentage of SA-β-gal positive cells in cycling (non-treated), early-arrested (2d palbociclib) and senescent (7d palbociclib) cells treated with siControl or siGSK3β. **e**, Gene set enrichment analysis (GSEA) comparing senescent (7d palbociclib) cells treated with siGSK3β versus siControl on SASP genes that were significantly (log2FC > 0.58, FDR < 0.05) increased in senescent cells compared to cycling cells. **f**, Senescence scores from the SenCat regression analysis on gene expression levels across cycling (non-treated), early-arrested (2d palbociclib) and senescent (7d palbociclib) cells treated with siControl or siGSK3β. Data shown as means ± s.d, from n=3 biological replicates. In **c** and **d,** data shown as means ± s.d. from n=4 biological replicates with identical symbol shapes across conditions denoting the same independent experiment. Statistical significance was determined using one-way ANOVA followed by two-sided Welch’s *t*-tests for pairwise comparisons with Benjamini–Hochberg correction for multiple comparisons (**a**), paired two-sided Student’s *t*-test comparing siGSK3β to siControl (**c**, **d**, **f**). *p < 0.05, ** p<0.01, n.s. p>0.05.

To test whether GSK3β contributes to altered FAO during senescence, we performed U-^13^C palmitate tracing. GSK3β knockdown significantly decreased m+2 labeling of TCA cycle intermediates from U-^13^C palmitate (**Fig. 5 c**, **Extended Data Fig. 5 e-g**). Notably, GSK3β depletion did not reduce the mRNA levels of most FAO-related genes (**Extended Data Fig. 5 h**), indicating that this effect is not driven by transcriptional changes. Consistent with this, mRNA and protein levels did not correlate for most FAO enzymes (**Extended Data Fig. 5 i**), pointing to post-transcriptional or post-translational regulation mechanisms. Together, these data show that senescent cells increase FAO which can be partially reversed by GSK3β depletion.

### Targeting GSK3β attenuates SASP expression and the senescent phenotype

Having shown that GSK3β depletion restores mtDNA replication and alleviates senescence-associated metabolic remodeling, we next asked whether these improvements translate into attenuation of downstream senescence phenotypes. Indeed, GSK3β knockdown markedly reduced SA-β-gal staining in senescent cells, indicating that targeting GSK3β reduces canonical markers of senescence (**Fig. 5 d, Extended Data Fig. 6 a**). To assess whether GSK3β depletion also suppresses SASP gene expression, we performed RNA sequencing and examined the SenMayo gene set^44^. GSK3β knockdown reverses the expression of a subset of SASP genes induced by palbociclib in RPE1 cells (**Fig. 5 e, Extended Data Fig. 6 b-d**). Moreover, scoring transcription profiles against core senescence markers from the SenCat^32^ regression model, revealed a significantly lower senescence score following GSK3β depletion (**Fig. 5 f**). Together, these findings link GSK3β-driven metabolic remodeling to SASP expression and demonstrate that targeting GSK3β broadly mitigates the senescent phenotype.

## Discussion

Mitochondrial dysfunction has been identified as a driver and hallmark of cellular senescence^3^. In this study we capture early stages of cell transition to senescence as triggered by palbociclib, revealing the gradual loss of mtDNA. This mtDNA depletion is driven by reduced mtDNA replication combined with cellular growth and increase in mitochondrial mass, rather than cytosolic mtDNA release^14^. Mechanistically, we identify hyperactive GSK3β in senescence as an upstream modulator linking metabolic remodeling and transcriptional *TFAM* suppression to decreased mtDNA replication, reduced mitochondrial membrane potential and SASP expression. Since we showed downregulation of mtDNA replication proteins is found in most senescent cell models^32^, and increased cell volume and mitochondrial mass are commonly observed in senescent cells^3,45^, we conclude that this mechanism also applies to other senescence models. Our experiments reveal an early-senescence entry phase characterized by reduced mtDNA levels, and we speculate that the previously described cytosolic release of mtDNA which is a prominent driver of SASP via cGAS–STING activation^46^ emerges at later stages of senescence.

Our phosphoproteomics data and functional analysis positions GSK3β as a negative modulator of mtDNA replication not only in senescence but also in other cellular states and cell types. GSK3β governs mtDNA copy number in part by limiting *TFAM* expression. The relationship between TFAM levels and mtDNA copy number has been established in multiple previous studies and genetic manipulation of TFAM levels has been demonstrated to overcome mtDNA copy number disease in animal models^28,47,48^. However, upstream signaling pathways controlling *TFAM* transcription remain poorly defined beyond the transcriptional coactivator PGC1α. Determining the upstream cues that drive increased GSK3β activity during senescence remains an open question.

In parallel with transcriptional suppression of *TFAM*, our metabolomics experiments indicate that metabolic constraints on nucleotide synthesis restrict mtDNA replication during senescence. Because aspartate is required for *de novo* pyrimidine synthesis, changes in aspartate availability can limit nucleotide production, a pathway closely tied to mitochondrial respiration and redox balance^41,42^. Prior work showed that nucleotide availability limits nuclear DNA replication in palbociclib-induced senescent RPE1 cells^49^. Our observation that aspartate supplementation partially restores mtDNA replication in senescent cells suggests that nucleotide availability can also constrain mitochondrial genome synthesis. Taken together, our results point to two complementary mechanisms through which GSK3β restricts mtDNA replication: suppression of *TFAM* and mitochondrial maintenance gene expression, and limitation of aspartate-derived nucleotide supply. Because GSK3β phosphorylates a broad repertoire of substrates across diverse signaling and metabolic pathways^39^, identifying the specific direct effectors driving reduced mtDNA replication remains challenging and will need further work.

Beyond senescence, GSK3β was found to influence neuronal progenitor proliferation and cell differentiation^50^. Specifically, GSK3β inhibition promotes proliferation, whereas GSK3β activation promotes differentiation^50^. Given the importance of mitochondrial dynamics and function during cell-fate transitions^51–53^, restricting mtDNA replication via altered GSK3β activity could provide a mechanism to regulate cell fate through mitochondrial remodeling. Notably, an inverse correlation between PC activity and mtDNA levels has also been observed during motor neuron differentiation^54^, suggesting that GSK3β-driven metabolic regulation of mtDNA maintenance may extend beyond senescence to govern cell-fate decisions.

Our results show that GSK3β depletion restores mtDNA levels, improves mitochondrial function and attenuates the senescence phenotype, including SASP expression and SA-β-gal activity. Recent evidence has linked mitochondrial metabolism to SASP expression through increased histone acetylation at SASP loci^9,11^. In particular, increased cytosolic acetyl-CoA derived from FAO increases histone acetylation in senescence^10^. Consistent with this, we also observe increased FAO in senescence even though the contribution of palmitate to TCA intermediates is smaller than glucose. Since GSK3β depletion reduced FAO, we speculate that GSK3β knockdown mitigates SASP expression through reduced histone acetylation.

Taken together, these findings link GSK3β-mediated metabolic and mitochondrial remodeling to senescence progression and SASP regulation. GSK3β inhibitors are already in clinical development for multiple diseases^55^ and our finding that GSK3β inhibition improves mitochondrial function and alleviates SASP expression points towards new therapeutic applications for GSK3β inhibitors in age-related conditions.

## Methods

### Cell culture and treatments

hTERT-RPE1 cells were maintained in DMEM/F12 (Gibco, 11320033) with GlutaMAX (Gibco) + 10% FBS (Gibco). Cells were screened for mycoplasma by PCR every 2-3 months. Senescence was induced by plating cells at low density (2000-3000 cells / cm^2^). The following day, the media was replaced with medium containing 1 µM palbociclib (MedchemExpress, HY-50767A) for six or seven days. Early-arrested cells were plated at 25000 cells / cm^2^ and cultured for 2 days in medium containing 1 µM palbociclib. Cells were incubated for the number of days specified and media was replaced every 2-3 days.

For GSK3β inhibition, cells were cultured for 6 days in palbociclib as described above, after which medium was replaced by medium containing 1 µM palbociclib and 1.4 µM Laduviglusib (MedchemExpress, HY-10182). For pyruvate carboxylase inhibition, 1 µM ZY-444 (MedChemExpress, HY-142870) was added to the medium on day 6.

Supplementation with aspartate was done by adding 10 mM L-Aspartic acid sodium salt monohydrate (Sigma, A6683) to the medium on day 6 of palbociclib treatment.

### hiPSC-derived neuron culture

Human induced pluripotent stem cells (iPSCs) with integrated doxycycline inducible NGN2-cassette were kindly provided by Mathias Müller from Novartis (Novartis AG, Basel, Switzerland)^56^. Neuronal differentiation was induced by culturing iPSCs for three days in a proliferation medium containing DMEM/F12 (Invitrogen, 31331), Pen/Strep (Invitrogen, 15070), B27 with Vit. A (Invitrogen, 17504-044), N2 supplements (Invitrogen, 17502-048), bhFGF at 10 ng/ml (Invitrogen, CTP 0261), hEGF at 10 ng/ml (Invitrogen, PHG 0315) and Doxycycline at 1 mg/L (Sigma, D9891). On day 3, neurons were frozen.

For experiments, frozen neurons were thawed and seeded on Poly-L-Lysine / laminin coated ibidi dishes (ibidi, 81158) and grown in Neurobasal Plus (Gibco, A3582901) medium supplemented with B27 Plus (Gibco, A3582801), 1 mM Glutamax (ThermoFisher, 35050038), 2 mg/ml doxycycline (Sigma, D9891), 0.2 µg/ml mouse laminin (ThermoFisher, 23017015), 0.5 mM cAMP (StemCell, 73886), 10 ng /ml of Human BDNF, GDNF, CNTF and NT3 (Peprotech, 450-02, 450-10, 450-13, 450-03). Supplements were aliquoted and freshly thawed before preparing a complete culture medium aliquot (mouse Laminin was kept at 4° C for up to 4 weeks). A complete medium aliquot was stored at 4 °C for maximally 7 days.

The day after thawing was counted as day 4. One third of culture medium was carefully replaced every 2-3 days to feed the neurons. At day 20, neurons were treated with 2.5 µM Laduviglusib (MedchemExpress, HY-10182) or DMSO. Three days later, neurons were stained with 1:50000 SYBR Gold (Invitrogen, S11494) and 1:1000 PKMito Orange (SpiroChrome, #SC053) for 30 minutes and washed once with PBS. Imaging medium was added and cells were left in the incubator at 37°C for 60 minutes prior to live-cell iSIM super-resolution imaging. Imaging medium was composed of Neurobasal minus phenol red (ThermoFisher, 12348017) supplemented with all additives listed for neuronal growth medium except doxycycline and cAMP.

### Generation of stable cell lines

200000 RPE1 cells were seeded in 6-well plate. The following day, cells were transduced with a mtKEIMA Lentivirus (LV-hCMV-(mt)mKeima-WPRE) produced by the Viral Vector Facility of the UZH Zurich (Addgene #131626) in the presence of 10 µg/ml protamine sulfate (Sigma, P4380). Cells were passaged for one week after which mtKEIMA expressing cells were sorted by FACS and further expanded. Images of cells expressing mtKEIMA were acquired using spinning disk confocal (Nikon).

### siRNA transfection

Cells were seeded at 10000 cells / cm2. The following day, cells were transfected using Lipofectamine RNAiMAX (Invitrogen) and siRNA at total final concentration of 27 nM. After 24 hours, cells were released and re-plated at low density (4000-6000 cells / cm2) into medium containing 1 µM palbociclib. Cells were then cultured for 7 days in palbociclib medium as described above until analysis.

For GSK3β knockdown, a mixture of 3 siRNAs was used: s6239, s6240, s6241. As negative control, On-TARGETplus Non-targeting Control Pool siRNA was used (D-001810-10-20, Dharmacon).

### Cell size measurements

Cell size was measured on a Multisizer 4e (Beckman) using Isotone II (Beckman) as a diluent and a 100 μm aperture. RPE1 cells were released by trypsinization, were resuspended in DMEM/F12 and diluted in 10 mL Isotone II before measuring. Average cell size per replicate was determined by fitting a gaussian to the cell size distribution, using X, Y of maximum Y and σ=1000 as initial guesses.

### Mitochondrial-enriched proteomics

#### Sample preparation

Cells were grown in T175 flasks and pellets were harvested by trypsinization, washed with PBS and stored at -80°C after flash freezing until further processing. The crude mitochondrial isolation protocol was adapted from Blanco-Fernandez and Jourdain^57^. Briefly, cell pellets were resuspended in 500 μl ice-cold Mitochondrial Isolation Buffer (210 mM mannitol, 70 mM sucrose, 10 mM HEPES/NaOH [pH 7.4]) supplemented with cOmplete protease inhibitor (Roche) and PhosSTOP phosphatase inhibitor (Roche) tablets. Cells were lysed by passing 30 times through a 22G needle. After addition of 1 mL of Mitochondrial Isolation Buffer, samples were spun down at 2000g for 5 min at 4°C. 1 mL supernatant was transferred to a new tube and the remaining 500 μl was passed again 30 times through a 22G needle and spun down at 2000 g for 5 min at 4C. The supernatant was added to the previously transferred supernatant. Samples were centrifuged at 13000 g for 20 minutes at 4°C and supernatant was removed. Mitochondrially enriched pellets were flash frozen until further processing for mass spectrometry. Mitochondrial pellets were re-suspended in urea buffer containing 8 M urea, 50 mM ammonium bicarbonate supplemented with cOmplete protease inhibitor (Roche) and PhosSTOP phosphatase inhibitor (Roche) tablets. Protein concentrations were measured by BCA assay (ThermoFisher). 70 micrograms of protein were reduced with 5 mM tris-2-carboxyethyl-phosphine (TCEP) at 37°C for 30 min and alkylated with 10 mM iodoacetamide at 37°C for 30 min in the dark. Urea concentration was brought down to 2M by dilution in 50 mM ammonium bicarbonate. 0.8 μg LysC (Wako 125-05061) was added and incubated for 1h at 37°C after which 1.4 μg trypsin (Promega V5111) was added to the samples for overnight incubation at 37°C. The following day, Peptides were cleaned up using C18 desalting spin columns according to Manufacturer’s instructions (ThermoFisher).

#### Liquid chromatography–tandem mass spectrometry (LC-MS/MS)

LC-MS/MS analysis was performed on an Orbitrap Exploris480 mass spectrometer (ThermoFisher) coupled to an Vanquish Neo liquid chromatography system (ThermoFisher). Peptides were separated using a reverse phase column (75 μm ID x 400 mm New Objective, in-house packed with ReproSil Gold 120 C18, 1.9 μm, Dr. Maisch GmbH) across a linear gradient from 7 to 35% in 120 min (buffer A: 0.1% (v/v) formic acid; buffer B: 0.1% (v/v) formic acid, 80% (v/v) acetonitrile). The DDA data acquisition mode was set to perform one MS1 scan followed by a maximum of 30 dependent scans with MS1 scans (R=60000, normalized AGC (%)=100 and max. IT set to auto), HCD fragmentation (NCE=28%), isolation windows (1.4 m/z) and MS2 scans (R=15000, normalized AGC (%)=200 and max. IT set to auto). A dynamic exclusion of 25s was applied and charge states lower than two and higher than seven were rejected for the isolation.

#### Data analysis

Acquired MS/MS spectra were analyzed using MaxQuant software version 1.5.2.8 with the Andromeda search engine. The spectra were searched against a human reference proteome FASTA database, including contaminants. The database search was performed using Trypsin/P specificity with a maximum of two missed cleavages. Carbamidomethylation of cysteine residues was set as a fixed modification, whereas oxidation of methionine was specified as a variable modification. Up to three variable modifications per peptide were allowed. Precursor mass tolerance was set to 10 ppm for the first search and 4.5 ppm for the main search. For FTMS MS/MS spectra, the fragment mass tolerance was set to 20 ppm, whereas a tolerance of 0.5 Da was applied for ITMS MS/MS spectra. Peptide, protein, and modification-site false discovery rates (FDRs) were controlled at 1%. Protein identification and quantification were performed using the label-free quantification (LFQ) workflow. Match Between Runs was enabled, using a matching time window of 0.7 min and an alignment time window of 20 min.

Proteins identified in “proteinGroups.txt” output table were filtered to remove decoy and common contaminants. Only proteins identified with more than two unique peptides were retained for further analysis. Protein intensity values were log2-transformed and missing values were imputed by random sampling from a normal distribution fitted to the lowest 1% of intensity values in the dataset. Proteins listed in MitoCarta 3.0 database^58^ (downloaded 18.10.2023) were considered for the subsequent analysis and median normalized. For each protein, differences in abundance and statistical analysis was performed with Welch’s two-sample t-test for each condition using the Benjamini-Hochberg false discovery rate (FDR) correction

For functional analysis, GSEA was performed using GSEApy in Python against the MitoCarta 3.0 pathways. Genes were ranked using a composite metric defined as the product of the log_2_(fold change) and the negative logarithm of the adjusted p-value (−10 ⋅ log_10_(*pvalue*)).

The mass spectrometry proteomics data have been deposited to the ProteomeXchange Consortium via the PRIDE [PMID: **39494541**] partner repository with the dataset identifier PXD086758.

### DNA sequencing

#### Sample preparation

Cells were grown in 10cm dishes and collected by trypsinization. Cell size was measured as described above. DNA was extracted with the Blood and Tissue Kit (Qiagen, 69504) according to Manufacturer’s instructions. An RNAse digestion step was included after cell lysis by incubation with 1 mg/mL RNAse (ThermoFisher, EN0531) for 30 minutes at 37°C. DNA samples were eluted in MiliQ and stored at -80°C before further analysis.

#### Sequencing and data analysis

DNA sequencing was performed at the Functional Genomics Center Zurich (FGCZ). Sequencing libraries were prepared using the Illumina TruSeq Nano DNA Library Preparation Kit and sequenced on Illumina NovaSeq X Plus platform with 150-bp paired-end reads. Adapter- and quality-trimming and read filtering were performed using fastp (v0.23.4). Pre-processed reads were mapped to the reference genome GRCh38.p13 with BWA mem (v0.7.18). mtDNA copy number and heteroplasmy frequencies were analyzed with mitoHPC^59^ (version 20240222). Mutation rate was determined by adding all read errors compared to the reference excluding heteroplasmies and normalizing to total number of mitochondrial reads for each sample.

### RNA sequencing

#### Sample preparation

Cells were grown on 6cm dishes. Cells were released with trypsin and collected in growth medium. After washing in PBS, RNA was extracted from the cell pellets using Qiagen’s RNeasy Kit (Qiagen, 74104) with On-Column DNAse treatment (Qiagen, 79254) according to Manufacturer’s instructions. RNA was eluted in RNAse-free water and stored at -80°C until further analysis.

#### Sequencing and data analysis

RNA sequencing was performed by the functional genomics center in Zurich. Illumina Stranded mRNA kit was used for library construction. Mapping and read count analysis were performed using Salmon^60^ (version 1.10.0). Reads were mapped onto GRCh38.p14 and aggregated to the gene level by merging ensemble identifiers. Differential expression analysis was performed using DeSeq2 in R using direct 1 v 1 comparisons. GSEA was performed using GSEApy in Python on MitoCarta 3.0 pathways^58^ and the SenMayo^44^ gene set. Genes were ranked by multiplying the log2FC value by the negative logarithmic p-value (−10 ⋅ log_10_(*pvalue*)). PGC1α target genes were taken from the CollecTRI database^61^ by taking all targets with PPARGC1A as source and weight > 0.

### Phospho-enriched proteomics

#### Sample preparation

Cells were grown in T75 flasks and pellets were harvested by trypsinization, washed with PBS and stored at -80C after flash freezing until further processing. Cell pellets were lysed by re-suspension in urea lysis buffer containing 8 M urea, 50 mM ammonium bicarbonate, and EDTA-free Pierce protease and phosphatase inhibitor tablets (ThermoFisher, A32961). Samples were sonicated and centrifuged at 14000 g for 15 minutes after which supernatants were transferred to new 1.5 mL tubes. Protein concentrations were measured by BCA assay (ThermoFisher). 720 micrograms of protein were reduced with 5 mM tris-2-carboxyethyl-phosphine (TCEP) at room temperature for 30 min and alkylated with 10 mM iodoacetamide at room temperature for 30 min in the dark. Urea concentration was brought down to 4M by dilution in 50 mM ammonium bicarbonate. 3.5 μg LysC (Wako 125-05061) was added and incubated for 3h at room temperature. Samples were further diluted to bring the urea concentration to 2M and were further digested with trypsin (Promega) at a 1:100 ratio overnight at 37°C. Samples were desalted on C18 columns (C18 3cc Water SepPak columns) according to manufacturer protocol and were lyophilized by SpeedVac. Enrichment of phospho-peptides was carried out using the High-Select Fe-NTA phosphopeptide enrichment kit (ThermoFisher, A32992) according to Manufacturer’s instructions. Enriched samples were directly re-suspended in 5% acetonitrile/5% formic acid for LC-MS/MS.

#### LC-MS/MS

LC-MS/MS analysis was performed on an Orbitrap Exploris480 mass spectrometer (ThermoFisher) coupled to a Vanquish Neo liquid chromatography system (ThermoFisher). Peptides were separated using a reverse phase column (75 μm ID x 400 mm New Objective, in-house packed with ReproSil Gold 120 C18, 1.9 μm, Dr. Maisch GmbH) across a linear gradient from 7 to 40% in 180 min (buffer A: 0.1% (v/v) formic acid; buffer B: 0.1% (v/v) formic acid, 80% (v/v) acetonitrile). The DDA data acquisition mode was set to perform one MS1 scan followed by a maximum of 30 dependent scans with MS1 scans (R=60000, normalized AGC (%)=100 and max. IT set to auto), HCD fragmentation (NCE=28%), isolation windows (1.4 m/z) and MS2 scans (R=30000, normalized AGC (%)=200 and max. IT set to auto). A dynamic exclusion of 90s was applied and charge states lower than two and higher than seven were rejected for the isolation.

#### Data analysis

Acquired MS/MS spectra were analyzed using MaxQuant software version 1.5.2.8 with the Andromeda search engine. The spectra were searched against the Homo sapiens reference proteome FASTA database. The database search was performed using Trypsin/P specificity with a maximum of two missed cleavages. Carbamidomethylation of cysteine residues was set as a fixed modification, whereas oxidation of methionine and phosphorylation of serine, threonine, and tyrosine [Phospho (STY)] were specified as variable modifications. Up to three variable modifications per peptide were allowed. Precursor mass tolerance was set to 10 ppm for the first search and 4.5 ppm for the main search. For FTMS MS/MS spectra, the fragment mass tolerance was set to 20 ppm. Peptides were required to have a minimum length of five amino acids. Peptide, protein, and phosphorylation-site false discovery rates (FDRs) were controlled at 1%. Protein identification and quantification were performed using the MaxQuant label-free quantification (LFQ) workflow. Match Between Runs was enabled.

Phosphosites identified in “Phospho (STY) Sites.txt” output table were filtered to remove decoy and common contaminants. Only phosphosites with a posterior error probability (PEP) < 0.01 and localization probability > 0.5 were considered. Phosphosites identified in all replicates in at least one considered condition were considered in the analysis (total 12579). Data were log2-transformed and median normalized across samples. Missing values were imputed by random sampling from a normal distribution derived from the lowest 1% intensity values in the dataset. Differential phosphorylation levels were assessed using one-way ANOVA and Tukey’s post hoc test. PhosX analysis^35^ was run for 10 000 iterations on peptides ranked by log_2_(fold change).

The mass spectrometry proteomics data have been deposited to the ProteomeXchange Consortium via the PRIDE [PMID: **39494541**] partner repository with the dataset identifier PXD085206.

### Metabolomics

#### Sample preparation

Cells were grown on 6cm dishes in triplicate and quadruplicates for the indicated time with indicated treatments after which medium was replaced by tracing medium: DMEM without glucose and pyruvate (Gibco, 11966025) supplemented with 10% delipidated FBS, 0.5 mM sodium pyruvate, 17.5 mM glucose, and 100 µM palmitate. Lipid depletion of FBS was performed by treating dialyzed FBS (Gibco) with fumed silica (Aerosil-380) according to previously published method^62^. For glucose tracing, glucose was replaced with U-^13^C Glucose (Cambridge Isotope Laboratories, CLM-1396-PK). For palmitate tracing, palmitate was replaced with U-^13^C Palmitate (Medchemexpress, HY-N0830S6). After 48h, 1 mL medium was collected and cells were washed 2x with ice-cold PBS and metabolites were extracted with 0.5 ml ice-cold methanol:acetonitrile:water 40:40:20, (v / v / v) supplemented with 0.5% formic acid. Plates were immediately scraped on ice and the lysates were transferred to a pre-cooled 1.5 ml Eppendorf tube. Samples were incubated with 50 µl 15% ammonium bicarbonate for 15 minutes on ice before centrifuging at 16000 g for 10 minutes at 4°C. Supernatants were transferred to MS vials and stored at -80°C until analysis.

Metabolites from the medium were extracted by mixing 200 µL medium with 800 µL ice-cold methanol:acetonitrile 1:1, (v / v) supplemented with 0.5% formic acid. After 10 minutes incubation on ice, samples were quenched by incubating with 90 µl 15% ammonium bicarbonate for 30 minutes on ice. Samples were centrifuged at 16.000 g for 10 minutes at 4°C and supernatant was transferred to MS vials and stored at -80°C until analysis.

Protein pellets were dried under nitrogen flow at room temperature and then resuspended in 120 µL 200 mM NaOH. Samples were boiled at 95° C for 20 minutes. Samples were vortexed and protein concentration was determined with BCA assay (ThermoFisher).

#### Liquid chromatography mass spectrometry (LC-MS)

LC-MS analysis was performed on an Orbitrap Astral mass spectrometer coupled to a Vanquish Horizon UHPLC System (ThermoFisher). Samples were analyzed in a randomized injection order. 5 µL of each sample was injected onto an XBridge® BEH Amide Column (130 Å, 2.5 µm, 2.1 mm X 150 mm, Cat. # 186006724, Waters) fitted with an XBridge® BEH Amide cartridge (130 Å, 2.5 µm, 2.1 mm X 5 mm, Cat. # 186007763, Waters). The column temperature was maintained at 25°C, and the flow rate was 0.15 mL/min.

Mobile phase A consisted of 95% aqueous solution containing 10 mM ammonium hydroxide and 10 mM ammonium acetate, adjusted to pH of 9.4, and 5% acetonitrile. Mobile phase B consisted of 100% acetonitrile. The gradient was programmed as follows: 0–2 min, 90%; 3–7 min, 75%; 8–9 min, 70%; 10–12 min, 50%; 13–14 min, 25%; 16–21 min, 0%; and 22–27 min, 90%, with linear transitions between consecutive steps.

Metabolites were detected in negative-ion mode. Full-scan MS1 spectra were acquired using the Orbitrap mass analyzer at a resolution of 120,000 at *m/z* 200. The ion-source settings were as follows: spray voltage: 2,800 V; ion-transfer tube temperature: 320 °C; vaporizer temperature: 30 °C; sheath gas: 35 arb; auxiliary gas: 10 arb; and sweep gas: 0.5 arb. Full-scan spectra were acquired over an *m/z* range of 70–1,000 using an RF-lens setting of 40%, a maximum injection time of 100 ms, and an absolute automatic gain control target of 1 × 10⁶ ions.

#### Data Analysis

Chromatographic peaks were manually integrated using Skyline software (version 26.1.0.057). Metabolites were identified by matching their accurate *m/z* values and retention times to those of authentic external standards. Integrated MS1 peak areas were used for subsequent data analysis. For tracer experiments isotope labeling was corrected for 13C and 15N natural abundances using the AccuCor2 package^63^ in R. For each sample, abundances were normalized to protein concentration as determined by BCA.

### Immunofluorescence

Cells were seeded on glass coverslips (#1.5H) and grown as described. Cells were fixed in 4% paraformaldehyde in PBS for 10 minutes at room temperature. Then, cells were washed 3 times with PBS and treated for 10 minutes with 0.1% Triton X-100 in PBS. Cells were incubated for 1h at room temperature in blocking solution: 1% BSA, 1% FBS, 0.03% Triton X-100 in PBS. Primary antibodies were diluted in blocking solution and incubated with the cells overnight at 4°C in a humidified chamber. After washing 3 times in blocking solution for 10 minutes, cells were incubated with the appropriate secondary antibody for 1h at room temperature and washed again 3 times for 10 minutes in blocking solution. Coverslips were mounted with Abberior liquid antifade mounting medium (Abberior). Images were acquired using iSIM (Visitech).

### Primary antibodies used for immunofluorescence analysis

The following primary antibodies were used for immunofluorescence: anti-AF488 (ThermoFisher, A11094, diluted at 1:500), anti-DNA (Progen, 61014, diluted at 1:50), anti-TOMM20 (Abcam, ab186735, diluted at 1:200).

### Secondary antibodies used for immunofluorescence analysis

The following secondary antibodies from Invitrogen were used for immunofluorescence at 1:2000 dilution: anti-Rabbit Alexa Fluor 488, anti-Mouse IgM Dylight 594.

### EDU labeling of mtDNA

Cells were grown on coverslips (#1.5H) in 24-well plates. Cells were incubated for 2h with 50 µM 5-ethynyl-2’-deoxyuridine (EdU) (Invitrogen, A10044) and for 1h with 100 nM Mitotracker DeepRed FM (Invitrogen, M46753). Cells were fixed in 4% paraformaldehyde in PBS for 10 minutes. Then, cells were washed 3 times with PBS and treated for 10 minutes with 0.1% Triton X-100 in PBS. Cells were incubated for 1h in blocking solution: 1% BSA, 1% FBS, 0.03% Triton X-100 in PBS. Cells were washed 3x in PBS before incubating 2x with Click-IT solution: 5 µM Alexa Fluor 488-Azide (Jena Bioscience), 4 mM copper sulfate, 10 mM sodium ascorbate (Sigma) in 100 µM TRIS pH 7.5 at room temperature for 30 minutes. Cells were again washed 3x in PBS before overnight incubation with 1:500 anti-AF488 (ThermoFisher, A11094) and 1:50 anti-DNA (Progen, 61014) in blocking solution at 4°C. The next day, cells were washed 3x with blocking solution before incubation with 1:2000 anti-Rabbit Alexa Fluor 488 (Invitrogen) and anti-mouse IgM Dylight 594 (Invitrogen) in blocking solution for 1h at room temperature. Cells were washed again 3x in blocking solution before mounting. Coverslips were mounted with Abberior liquid antifade mounting medium (Abberior). Images were acquired using iSIM (Visitech).

### Live-cell treatments (dyes)

#### TMRE

Cells were incubated with 50 nM TMRE (Invitrogen, T669) for 30 minutes followed by rinsing in PBS. Images were acquired using iSIM (Visitech).

#### SYBR Gold

Cells were incubated with 1:30000 SYBR Gold (Invitrogen, S11494) for 30 minutes followed by rinsing in PBS. Images were acquired using iSIM (Visitech).

#### PKMito Orange

Cells were incubated with 1:1000 PKMito Orange (PKMO, Spirochrome) for 30 minutes followed by rinsing twice in PBS. Images were acquired using iSIM (Visitech).

#### MitoSOX

Cells were incubated with 5 µM MitoSOX Red (Invitrogen, M36007) for 2h followed by rinsing in PBS. Images were acquired using spinning disk confocal (Nikon).

### SA-β-gal staining

#### Sample preparation

Cells were cultured on glass-bottom 6-well plates (Ibidi). Following treatments, cells were fixed in 0.2% glutaraldehyde in 0.1 M phosphate buffer (prepared from 0.1 M sodium phosphate monobasic and 0.1 M sodium phosphate dibasic) for 5 min at room temperature. Cells were washed twice with PBS and incubated with 2 mL of SA-*β* -gal staining solution containing 1 mg/mL X-Gal, 5 mM potassium ferrocyanide, 5 mM potassium ferricyanide, 2 mM magnesium chloride, 150 mM sodium chloride, 24 mM sodium phosphate dibasic, and 8 mM citric acid monohydrate (adjusted to pH 6.0).

After incubation for 16 h at 37°C, the staining solution was replaced with PBS containing 200 ng/mL DAPI (Abcam) and incubated for 10 min at room temperature. Cells were then washed twice with PBS, rinsed once in methanol, air-dried, and stored at 4 ^∘^C prior to imaging.

#### Data acquisition

Brightfield and widefield fluorescence images were acquired using a Nikon Ti2-E microscope equipped with a Nikon DS-FI3 color camera and a Plan Fluor 10 × air objective (NA = 0.3). DAPI was excited using a 405 nm laser source. For each well, 11 regions of interest (ROIs) were randomly selected using NIS-Elements JOBS software with active Perfect Focus System (PFS).

#### Image Quantification

Images were blinded and manually analyzed. Total cell numbers per image were quantified by manually counting nuclei on the DAPI channel. SA-*β*-gal-positive cells were manually counted from the RGB brightfield channel based on the presence of blue cytoplasmic staining. For each biological replicate, cell counts across all acquired fields per well were pooled to calculate the final percentage of SA-*β*-gal-positive cells.

### Western blotting

Following specified treatments in 6-well plates, cells were lysed on ice in ice-cold RIPA buffer (Thermo Fisher) supplemented with cOmplete protease inhibitor and PhosSTOP phosphatase inhibitor cocktails (Roche). Plates were scraped, and lysates were transferred to microcentrifuge tubes and centrifuged at 14,000 × *g* for 10 min at 4°C. Protein concentrations in the cleared supernatants were determined using a BCA protein assay kit (Thermo Fisher). Samples were mixed with 4X LDS sample buffer (Invitrogen) containing 5% *β*-mercaptoethanol to a final 1X concentration. Equal amounts of protein were loaded onto mPAGE 4–20% Bis-Tris gels (Merck) and resolved in 1X MOPS SDS running buffer (Invitrogen). Separated proteins were transferred onto 0.2 *μ*m nitrocellulose membranes (Bio-Rad) using the Trans-Blot Turbo Transfer System (Bio-Rad). Membranes were blocked for 1 h at room temperature in 3% bovine serum albumin (BSA) in Tris-buffered saline containing 0.1% Tween-20 (TBS-T), and then incubated with primary antibodies diluted in 3% BSA/TBS-T overnight at 4°C. Following three washes in TBS-T, membranes were incubated with secondary antibodies in 3% BSA/TBS-T for 1 h at room temperature. After three additional washes in TBS-T, blots were developed using enhanced chemiluminescent (ECL) substrate solutions (Thermo Fisher 34095, 34578) according to the manufacturer’s instructions.

### Antibodies used for western blot

The following primary antibodies were used for western blots: anti-GSK3β (Abcam, AB32391-1008, diluted 1:1000), anti-Vinculin (Sigma, ZMS1086, diluted 1:3000). Secondary antibodies used at 1:5000 were anti-rabbit IgG HRP (Invitrogen, 31460) and anti-mouse IgG HRP (Invitrogen, 31430).

### Spinning Disk Confocal Microscopy

MitoSOX and mtKeima imaging was performed on a Nikon Eclipse Ti2 microscope with spinning disk confocal unit (ConfocalNL). Images were recorded on a Hamamatsu Orca Fusion BT camera with 60x 1.2 CFI Plan Apo VC Water objective. MitoSOX Red fluorescence was excited using 405 and 488 nm laser lines with 405/488/532/647 bandwidth excitation filter and collected using a 600/52 nm emission filter. mtKeima fluorescence was excited using 405 and 561 nm laser lines with 405/488/532/647 bandwidth excitation filter and collected using a 600/52 nm emission filter. Live cell imaging was performed at 37°C, 5% CO2, in DMEM/F12 medium without phenol red (Gibco, 21041025) + 10% FBS.

### Instant SIM (iSIM)

Instant structured illumination microscopy (iSIM) images were acquired on a Visitech VT iSIM mounted on an Evident IXplore IX83 inverted microscope with incubation system (Okolab, 37 °C, 5% CO2). Samples were excited with 488-nm, 561-nm and 640-nm laser lines and images were collected with a Hamamatsu ORCA-QUEST camera. Images were acquired with an Olympus 100x/NA 1.5 (UPLAPO100XOHR) oil immersion objective. Live-cell imaging was performed in DMEM/F12 medium without phenol red (Gibco, 21041025) + 10% FBS.

### Lattice SIM

Live cell super-resolution imaging was performed with a Zeiss Elyra7 equipped with Lattice SIM2 (Carl Zeiss Microscopy) using a 9-phased imaging protocol for the 561 nm channel. Single Z-plane focused images were acquired at 37°C, 5% CO2 and 95% relative humidity. The images were then reconstructed on the Zen Black platform (Carl Zeiss Microscopy) with a two-step SIM2 function. Live-cell imaging was performed in Leibovitz’s medium without phenol red (Gibco, 21083027).

### Image Analysis

#### Deconvolution

iSIM images on PKMO and SYBR Gold were deconvolved using the Richardson-Lucy deconvolution algorithm implemented in Python and run for 10 iterations. Code was adapted from https://pubmed.ncbi.nlm.nih.gov/28057586/.

#### Mitochondrial morphology analysis

Mitochondria were segmented from each dataset using a manually trained Ilastik^64^ classifier and converted into binary masks. Objects smaller than 90 µm^2^ were excluded from the mitochondrial mask. Skeletonized mitochondrial masks were generated, and mitochondrial length was quantified using Skan^65^ in Python. Total mitochondrial length was defined as the sum of all branch lengths per mitochondrion, omitting branches shorter than 100 nm.

Average mitochondrial length per cell was determined from single-plane, focused Lattice-SIM images. Individual cells were manually segmented based on the mitochondrial channel using Napari. For all subsequent analyses, cell boundaries were consistently defined via manual segmentation of the mitochondrial signal.

### mtDNA and EDU quantification

Quantification of mtDNA was performed on maximum-intensity Z-projection images. An Ilastik classifier was manually trained to compute mtDNA signal probabilities for each dataset. mtDNA foci centers were identified by applying the peak_local_max function (scikit-image) to probability regions exceeding 0.5 that were larger than 5 pixels. Mitochondria were segmented and analyzed as described above, and mtDNA foci localized outside of mitochondrial masks were excluded from downstream analyses.

EdU signal intensity per mtDNA focus was quantified by measuring the maximum pixel intensity within a 7-pixel-radius (322 nm) circular region centered on each focus. Background correction was performed by subtracting the median EdU intensity measured within the cytosol of each cell. The cytosolic region was defined using manually annotated cell masks from which the mitochondrial mask was subtracted. The threshold to define EdU-positive foci was determined by applying Otsu’s method to the distribution of EdU signal intensities across mtDNA foci in untreated control cells.

#### Cytosolic mtDNA quantification

Cytosolic mtDNA quantification on immunofluorescence images was done by training yolo26n-pose.pt You Only Look Once (YOLO)^66^ object detection model (Ultralytics) on manually annotated cytosolic mtDNA foci determined on an overlay of both the TOMM20 and DNA channels. Detections were verified manually for a subset of images to confirm correct detection by the model.

#### Mitochondrial membrane potential

iSIM image stacks were blinded and converted to maximum-intensity Z-projections, and mitochondria were segmented from the TMRE channel using maximum-normalized intensity values. For each cell, TMRE background correction was performed by subtracting the median cytosolic signal intensity, and the average normalized signal intensity within the mitochondrial mask was calculated.

#### MitoSOX quantification

Single-plane confocal images of the 405-nm signal were background-corrected by subtracting the mean signal intensity measured within a manually defined cytosolic region, followed by smoothing with a Gaussian filter (*σ* = 2). Signals were segmented using the global 99th percentile intensity of each dataset as a threshold, and the mean intensity of the resulting segmented signal was calculated per cell.

#### Mito Index

Mitochondria were segmented from single-plane confocal images acquired using the 488 nm and 561 nm excitation channels. For each cell and channel, background correction was performed by subtracting the median cytosolic signal intensity. The total signal intensity within the mitochondrial mask was multiplied by the mask area. The mito-index per cell was calculated as the ratio of the 561 nm channel signal to the sum of the 488 nm and 561 nm channel signals.

### Statistics and reproducibility

Statistical analyses were performed in Python using the packages SciPy and statsmodels. For imaging experiments, statistical tests were performed on biological replicate means (n≥3), while data are presented as box plots displaying the distribution of all single cells with replicate means overlaid. For other experiments, analyses were performed on individual measurement points and data are presented as mean values with error bars indicating the standard deviation (n ≥3). The results shown are representative of at least three independent experiments. Statistical significance between two groups was determined using paired two-tailed Student’s *t*-test. One-way ANOVA was used for comparisons among three groups with a single independent variable. Additional details on statistical tests, sample sizes, and corrections are provided in the figure legends.

## Data availability

Phospho-proteomics data have been deposited to the ProteomeXchange Consortium via the PRIDE [1] partner repository with the dataset identifier PXD085206 and 10.6019/PXD085206”. Mitochondrial enriched proteomics data have been deposited to the ProteomeXchange Consortium via the PRIDE [1] partner repository with the dataset identifier PXD086758 and 10.6019/PXD086758”. The RNA-sequencing data generated in this study have been deposited in the NCBI Gene Expression Omnibus (GEO) under accession code GSE352665.

## Code availability

Code used to deconvolve iSIM images is available on GitHub: https://github.com/kleele-lab/iSIM

## Acknowledgments

We thank Madhav Jagannathan, Alicia Smith and Thomas Misgeld for feedback on the manuscript. We thank Rubén Torregrosa-Muñumer for his advice on pyruvate carboxylase inhibition experiments. We thank the Functional Genomic Center Zurich (FGCZ) for carrying out sequencing experiments and assisting with data analysis. We thank ScopeM (ETHZ) and the Center for Microscopy and Image Analysis (UZH) for imaging support.

## Author contributions

K.W. and T.K. conceived the project and designed experiments. K.W. performed imaging experiments and analysis involving RPE1 cells. A.K. and K.W. performed imaging experiments and analysis on iPSC-derived neurons. K.W., S. M. and F.U. performed phospho-proteomics and data analysis. K.W. and F.U. performed mitochondrial enriched proteomics and data analysis. K.W., B.D.M. and E.P. performed phosX analysis. K.W., C.L. and N.N. performed tracing metabolomics. K.W. and C.L. performed metabolomics data analysis. K.W. performed the western blots. K.W. performed sequencing experiments and data analysis. T.K. G.E.N. R.J.M. and E.P. supervised the project, K.W. and T.K. designed figures and wrote the manuscript, with input from all authors.

