## Extended Data Figures an Legends for "Increased GSK3β activity inhibits mtDNA replication and impairs mitochondrial function in senescence"

### Extended Data Fig. 1

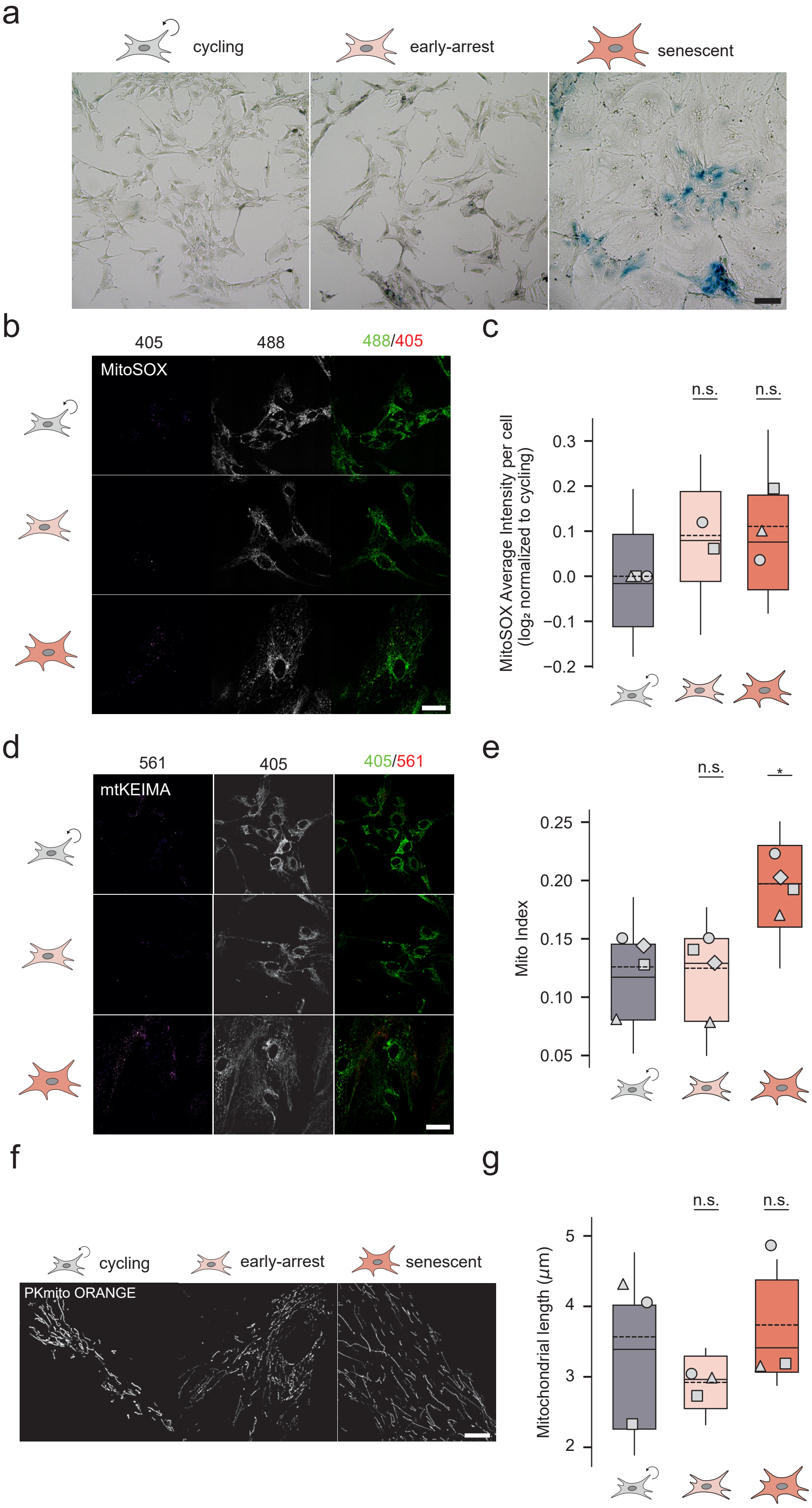

**Extended Data Fig. 1: Mitochondrial function in cell cycle arrest.** **a**, Representative phase-contrast images of cells stained for SA-β-gal across cycling (non-treated), early-arrest (2d palbociclib) and senescent (7d palbociclib) RPE1 cells. Scale bar, 100 μm. **b-g**, Imaging of mitochondria in cycling (non-treated), early-arrest cells (2d palbociclib) and senescent (6d palbociclib) cells. **b**, Confocal microscopy images of cells stained with MitoSOX Red. Excitation laser wavelengths are indicated. 405 nm excitation is specific to superoxide. Scale bar, 50 μm. **c**, $Log_2$(fold change) of mitochondrial superoxide intensity (405 nm excitation) per cell normalized to cycling. Grey symbols show the mean of each biological replicate (n=3), with identical symbol shapes across conditions denoting the same independent experiment. **d**, Confocal microscopy on mtKEIMA expressing cells. Acidic mitochondria are excited with 561 nm whereas neutral mitochondria are excited with 405 nm. Scale bar, 50 μm. **e**, Mitophagy per cell as calculated by the Mito Index (see Methods). Grey symbols show the mean of each biological replicate (n=4), with identical symbol shapes across conditions denoting the same independent experiment. **f**, Representative live-cell lattice SIM images of mitochondria stained with PKmito ORANGE. Scale bar, 10 μm. **g**, Average mitochondrial length per cell. Grey symbols show the mean of each biological replicate (n=3), with identical symbol shapes across conditions denoting the same independent experiment. Box plots display median (solid line), mean (dashed line), 25th–75th percentiles (box), and 10th–90th percentiles (whiskers) in **c, e, g**. Statistical significance was derived using one-way ANOVA on replicate means followed by Dunnett’s multiple comparisons test against cycling (**c**, **e**, **g**). *$p < 0.05$, n.s. $p > 0.05$.

### Extended Data Fig. 2

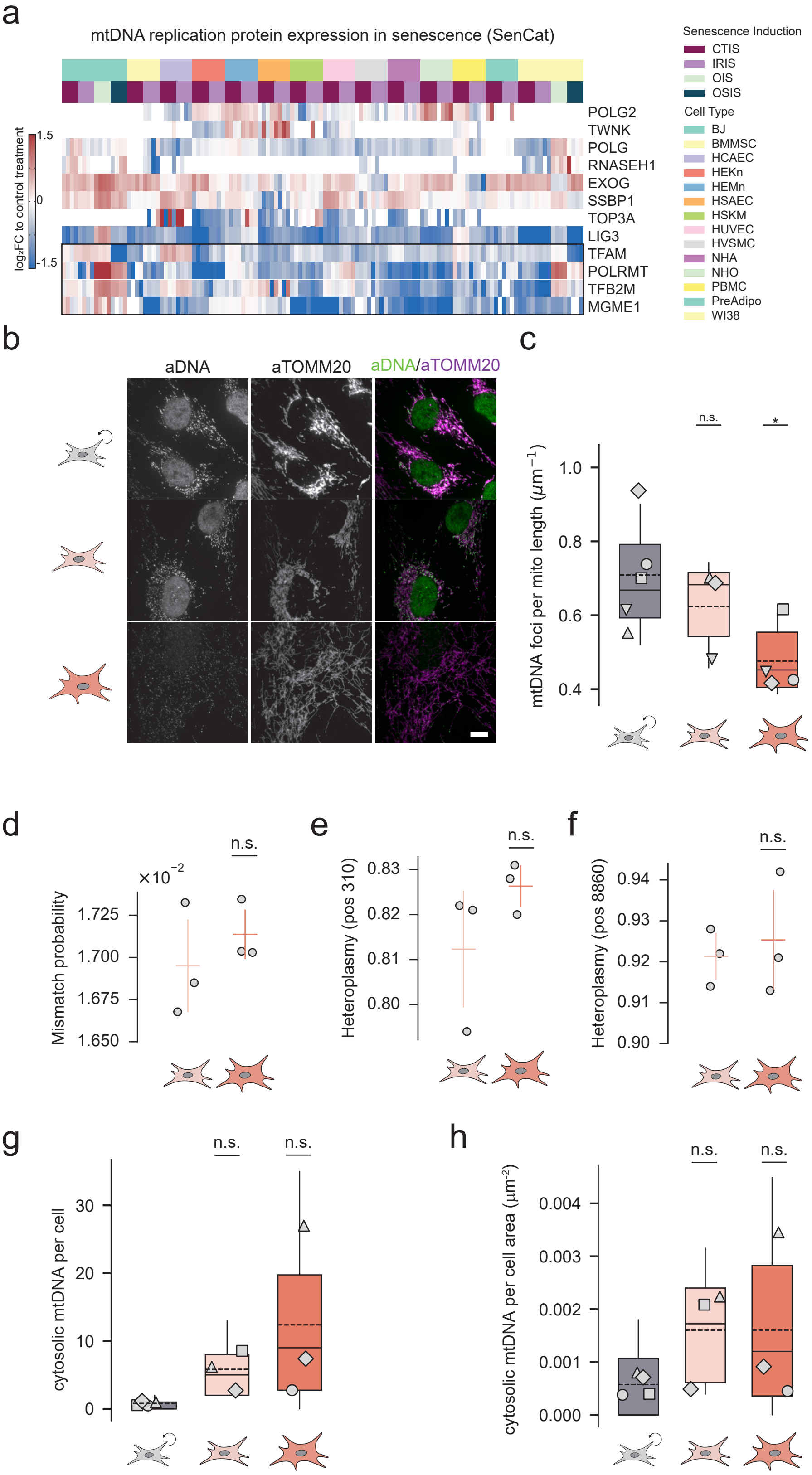

**Extended Data Fig. 2: mtDNA concentration decreases in senescence.** **a**, $Log_2$(fold change) of protein levels involved in mtDNA replication from the SenCat[4] senescence dataset for multiple cell types and senescence inducers compared to non-senescent control cells. Senescence induced by chemotherapy (CTIS), ionizing radiation (IRIS), oncogene overexpression (OIS) and oxidative stress (OSIS). Proteins found downregulated in palbociclib induced senescence are outlined. **b**, **c**, mtDNA analysis across cycling (non-treated), early-arrest cells (2d palbociclib) and senescent (6d palbociclib) RPE1 cells. **b**, Representative immunofluorescence iSIM images of DNA and TOMM20. Scale bar, 10 μm. **c**, mtDNA foci per mitochondrial length in RPE1 cells. **d-f**, DNA sequencing across early-arrest (2d palbociclib) and senescent (6d palbociclib) cells. Data shown as means ± s.d, from n=3 biological replicates. **d**, Mutation frequency (insertion, deletion or mismatch) between reference sequence and sequencing reads on the mitochondrial genome. **e**, **f**, Fraction of heteroplasmy at position 310 (**e**) and 8860 (**f**) on the mitochondrial genome. **g**, **h**, Cytosolic mtDNA from immunofluorescence iSIM images of DNA and TOMM20 across cycling (non-treated), early-arrest cells (2d palbociclib) and senescent (6d palbociclib) cells. **g**, Cytosolic mtDNA foci per cell. **h**, Cytosolic mtDNA foci per cell normalized to cell area. Grey symbols show the mean of each biological replicate ($n \geq 3$), with identical symbol shapes across conditions denoting the same independent experiment; box plots indicate median (solid line), group mean (dashed line), 25th–75th percentiles (box), and 10th–90th percentiles (whiskers) in **c**, **g**, **h**. Statistical significance was derived using one-way ANOVA on replicate means followed by Dunnett’s multiple comparisons test against cycling (**c**, **g**, **h**), using two-sided unpaired Student's t-tests (**d-f**). *$p < 0.05$, n.s. $p > 0.05$.

### Extended Data Fig. 3

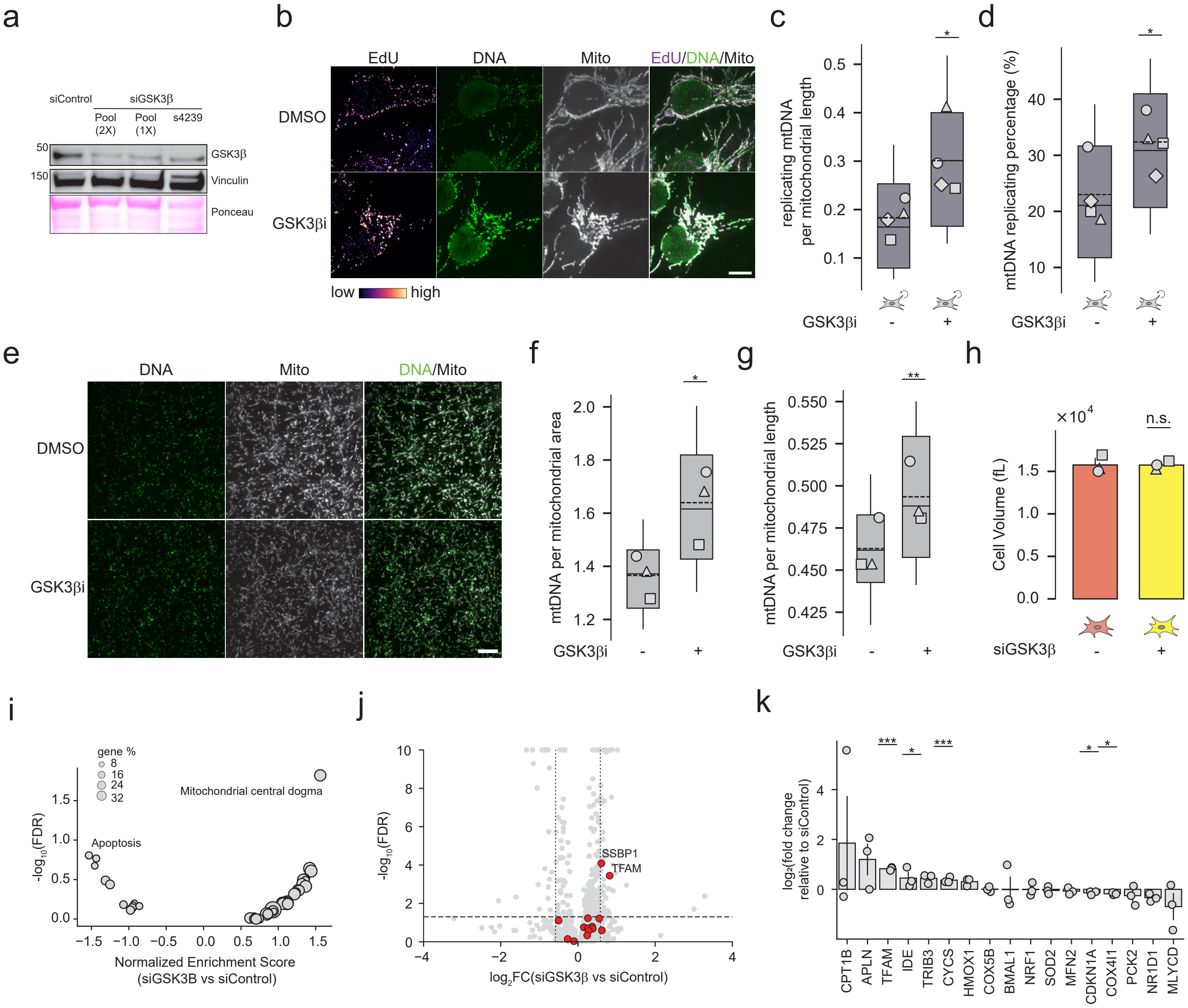

**Extended Data Fig. 3: mtDNA replication regulation by GSK3β. a**, Western blot analysis on GSK3β in senescent (7d palbociclib) RPE1 cells to optimize siRNA-mediated GSK3β depletion. Cells were either treated with 27 nM non-targeting control siRNA or GSK3β siRNA mix of 3 siRNAs (Pool) at 54 nM (2X) or 27 nM (1X) or with 27 nM single siRNA (s4239). 1X Pool siRNA transfection protocol resulted in the most efficient depletion of GSK3β and was used for all other experiments. **b**, Representative iSIM images of cycling (non-treated) RPE1 cells treated with DMSO and Laduviglusib (GSK3βi) and labeled for replicating mtDNA (EdU), mtDNA (anti-DNA) and mitochondria (Mitotracker DeepRed). Scale bar, 10 μm. **c**, **d**, Replicating mtDNA per mitochondrial length (**c**) and percentage of replicating mtDNA (**d**) in DMSO and GSK3βi treated cycling cells. **e**, Representative iSIM images showing hiPSC-derived neurons treated with DMSO or Laduviglusib (GSK3βi) where mitochondria (PKmito ORANGE) and DNA (SYBR Gold) were labeled. Scale bar, 10 μm. **f**, **g**, mtDNA foci per mitochondrial area (**f**) and mtDNA foci per mitochondrial length (**g**) in hiPSC-derived neurons treated with DMSO or Laduviglusib (GSK3βi). **h**, Cell volume measurements of senescent (7d palbociclib) cells treated with either non-targeting siRNA or GSK3β siRNA. Data are shown as mean ± s.d. from n=3 biologically independent experiments. **i**, GSEA of MitoCarta 3.0[2] pathways on gene expression levels comparing senescent (7d palbociclib) cells treated with GSK3β siRNA (siGSK3β) to non-targeting control siRNA (siControl). **j**, Volcano plot highlighting genes involved in mtDNA replication in siGSK3β versus siControl cells. Only genes in MitoCarta 3.0 are shown. Significantly altered genes are annotated (log2FC > 0.58, FDR < 0.05). **k**, $Log_2$(fold change) expression levels of PGC1α target genes according to CollecTRI[5] in siGSK3β versus siControl cells. Data are shown as mean ± s.d. from n=3 biological replicates. Grey symbols show the mean of each biological replicate (n=4) in **c, d**, and (n=3) in **f, g**, with identical symbol shapes across conditions denoting the same independent experiment; box plots indicate median (solid line), group mean (dashed line), 25th–75th percentiles (box), and 10th–90th percentiles (whiskers). Statistical significance was derived from using paired two-sided Student's t-tests on replicate means (**c**, **d**, **f**, **g**, **h**), from DeSeq2 analysis directly comparing siGSK3B to siControl with Benjamini–Hochberg correction for multiple comparisons (**k**). *$p < 0.05$, ** $p<0.01$, ***$p<0.001$, n.s. $p > 0.05$.

### Extended Data Fig. 4

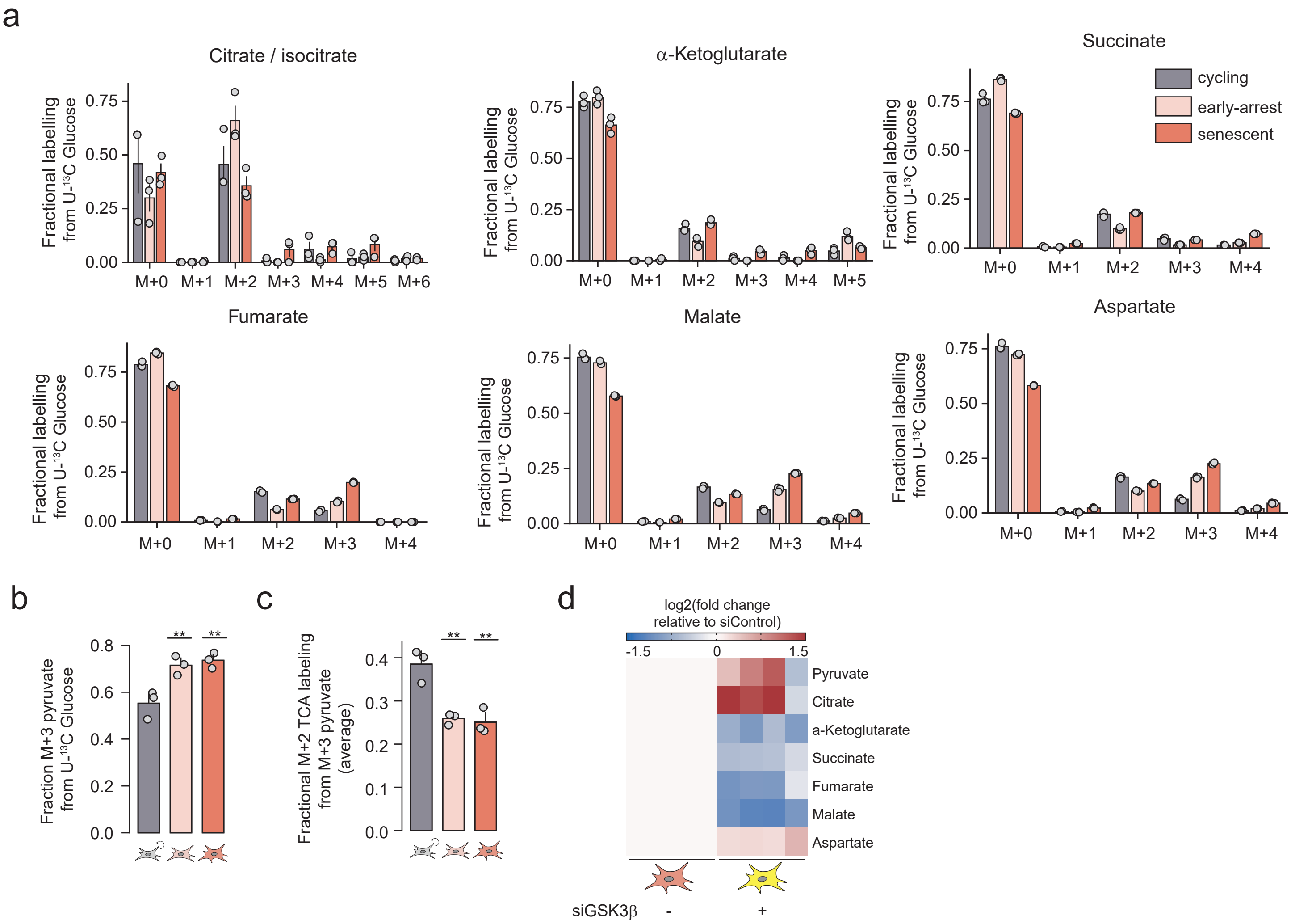

**Extended Data Fig. 4: Metabolic alterations in senescent cells.** **a-c**, Stable isotope tracing with [U-$^{13}C$] glucose in cycling (non-treated), early arrest (1d palbociclib) and senescent (7d palbociclib) cells. **a**, Mass distribution vector of citrate, α-ketoglutarate, succinate, fumarate, malate and aspartate during [U-$^{13}C$] glucose tracing. **b**, Pyruvate m+3 labeling. **c**, Average m+2 labeling from m+3 pyruvate to the TCA cycle intermediates citrate, α-ketoglutarate, succinate, fumarate, malate, aspartate. **d**, $Log_2$(fold change) of indicated total metabolite abundances comparing senescent (7d palbociclib) cells treated with GSK3β siRNA (siGSK3β) to non-targeting control siRNA (siControl). Data are presented as mean ± s.d. from n=3 biological replicates. Statistical significance was determined using one-way ANOVA followed by Dunnett’s multiple comparisons test against cycling (**b**, **c**). *$p < 0.05$, ** $p<0.01$, ***$p<0.001$, ****$p<0.0001$, n.s. $p > 0.05$.

### Extended Data Fig. 5

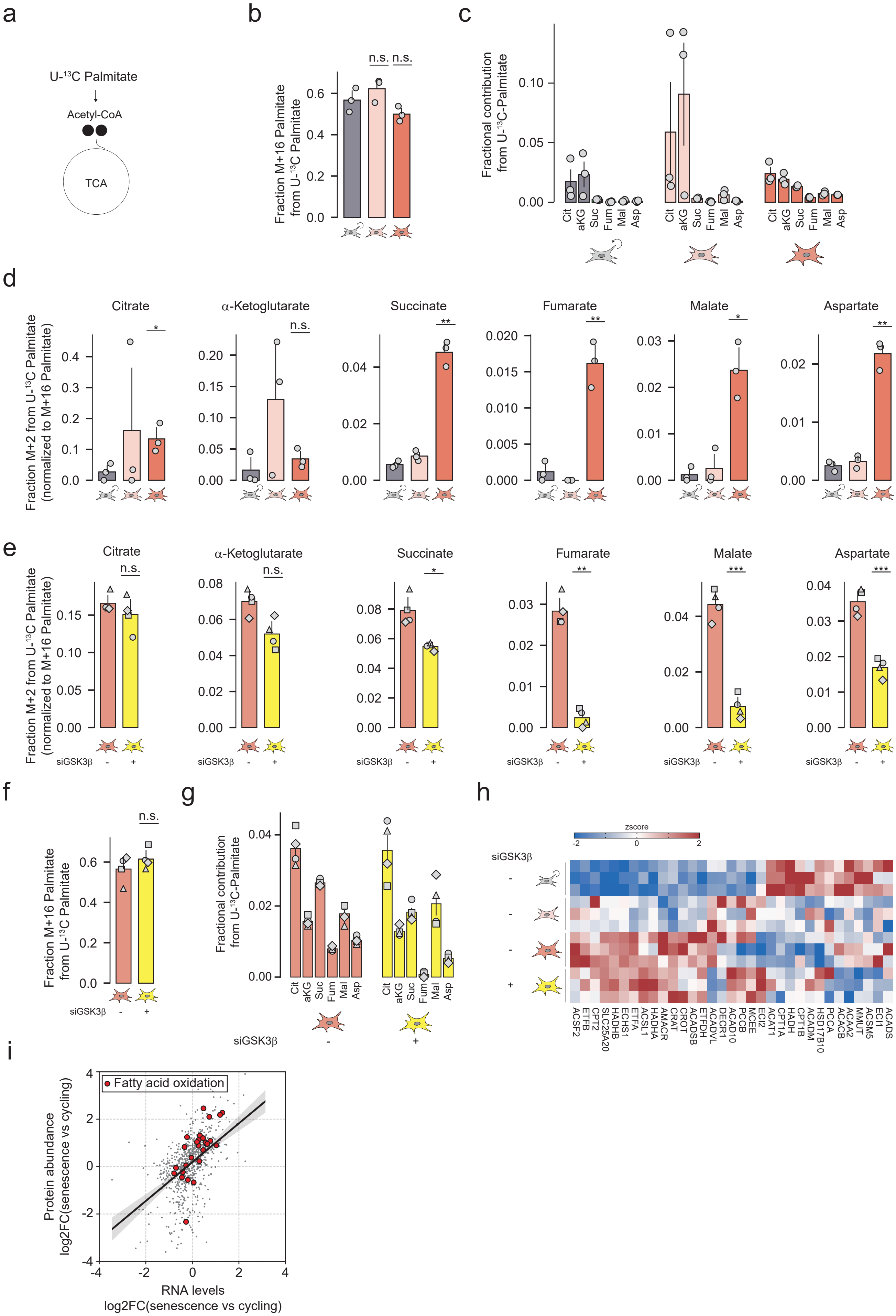

**Extended Data Fig. 5: GSK3β regulates fatty acid oxidation in senescence.** **a-d**, Stable isotope tracing with [U-$^{13}C$] palmitate tracing in cycling (non-treated), early arrest (1d palbociclib) and senescent (7d palbociclib) cells. **a**, Schematic representation of TCA labeling from [U-$^{13}C$] palmitate. **b**, Palmitate m+16 labeling in media containing [U-$^{13}C$] palmitate. **c**, Fractional contribution of [U-$^{13}C$] palmitate to TCA cycle intermediates citrate (Cit), α-ketoglutarate (aKG), succinate (Suc), fumarate (Fum), malate (Mal), aspartate (Asp). **d**, m+2 over m+16 palmitate labeling ratio of TCA intermediates in media containing [U-$^{13}C$] palmitate. **e-g**, Stable isotope tracing with [U-$^{13}C$] palmitate in senescent (7d palbociclib) cells treated with GSK3β siRNA (siGSK3β) to non-targeting control siRNA (siControl). **e**, m+2 over m+16 palmitate labeling ratio of TCA intermediates in media containing [U-$^{13}C$] palmitate. **f**, Palmitate m+16 labeling in media containing [U-$^{13}C$] palmitate. **g**, Fractional contribution of [U-$^{13}C$] palmitate to TCA cycle intermediates citrate (Cit), α-ketoglutarate (aKG), succinate (Suc), fumarate (Fum), malate (Mal), aspartate (Asp). **h**, Expression of genes involved in fatty acid oxidation across cycling (non-treated), early-arrested (2d palbociclib) and senescent (7d palbociclib) cells treated with siControl or siGSK3β. **i**, Correlation between RNA transcript levels and mitochondrial protein abundance in senescent (7d palbociclib) versus cycling (non-treated) RPE1 cells. Genes involved in fatty acid oxidation are highlighted. Black line represents linear regression fit through all data with shaded area representing the 95% confidence interval. Data are presented as mean ± s.d. from n=3 biological replicates in **b-d** and n=4 biological replicates with identical symbol shapes across conditions denoting the same independent experiment in **e-g**. Statistical significance was determined using one-way ANOVA followed by two-sided Welch’s $t$-tests for pairwise comparisons with Benjamini–Hochberg correction for multiple comparisons (**b, d**), paired two-sided $t$-test comparing siGSK3β to siControl (**e**, **f**). *$p < 0.05$, ** $p<0.01$, ***$p<0.001$, n.s. $p > 0.05$.

### Extended Data Fig. 6

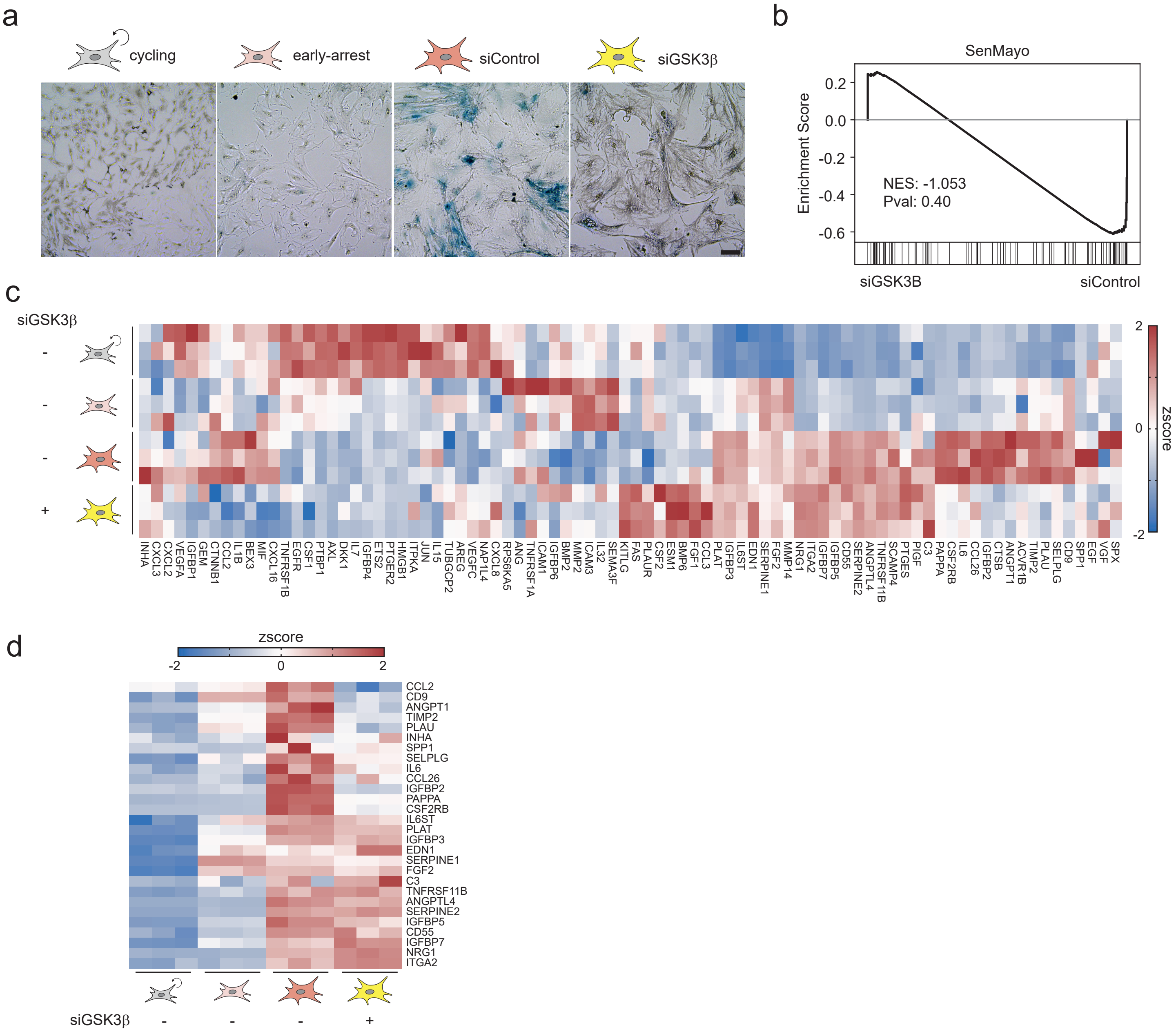

**Extended Data Fig. 6: GSK3B knockdown decreases SASP expression in senescence.** **a**, Representative phase-contrast images of cells stained for SA-β-gal in cycling (non-treated), early-arrested (2d palbociclib) and senescent (7d palbociclib) cells treated with GSK3β siRNA (siGSK3β) to non-targeting control siRNA (siControl). Scale bar, 100 µm. **b**-**d**, RNAseq across cycling (non-treated), early-arrested (2d palbociclib) and senescent (7d palbociclib) cells treated with siControl or siGSK3β. **b**, Gene set enrichment analysis on SenMayo in siGSK3β versus siControl. **c**, Expression of SenMayo genes. **d**, Expression of SenMayo genes (SASP) that were significantly (log2FC $> 0.58$, FDR $< 0.05$) increased in senescent (siControl) compared to cycling cells.
